# Sweet spots, not hotspots: how regional amino-acid composition predicts clustered sugar modification across the soluble proteome

**DOI:** 10.64898/2026.11.25.769258

**Authors:** Filip Rumenovski, Charlie Fehl

**Author notes:** **Lead contact:** Charlie Fehl.

## Abstract

Enzymes commonly find substrates through distinct, short recognition motifs, but some enzymes act outside this trend by modifying thousands of substrates as systems-level regulators of biological functions. In all animals and plants, a key example is the promiscuous glycosyltransferase O-GlcNAc transferase (OGT), which modifies over 10,000 human proteins by adding the monosaccharide O-linked N-acetylglucosamine (O-GlcNAc) to serine and threonine residues. The OGT enzyme in all metazoan species seems to act without a strong, universal protein-recognition consensus, and how it selects where to act remains unclear. Here, we developed a cross-species sequence classifier suggesting that regional amino-acid chemistry helps determine where OGT modification occurs. In human proteins, the model revealed that O-GlcNAc sites self-clustered fourfold more strongly than phosphorylation sites, even after accounting for matched residue types within the same protein. We found that the regional amino acid composition of OGT’s protein substrates was sufficient to predict these clusters with disorder and serine/threonine density held constant, and identified which stretch of an individual protein carried O-GlcNAc modification clusters. Across evolutionary orthologs of OGT and substrate proteins in six different species, OGT’s regional composition preferences were conserved above a within-protein null, even where exact acceptor positions were mutated across species. Finally, an OGT substrate region predictive model trained on human proteins recovered OGT substrate cluster regions in the rice plant (*Oryza sativa*) even without alignment, and the reciprocal rice-to-human transfer also succeeded. These results show how a promiscuous enzyme can generate organized output: specificity can be encoded in regional substrate chemistry, not only in an enzyme’s recognition motif.

## Introduction

Enzyme specificity is generally understood as a problem of recognition. In the standard model, a protein post-translational modification (PTM) “writer” enzyme carries a substrate-binding surface complementary to a short sequence on each substrate. The residues in that sequence help determine whether a site is modified. The serine/threonine phosphorylation landscape (the kinome) provides a canonical PTM reference case: the human genome encodes several hundred serine/threonine kinases for its thousands of kinase substrates.^1^ Individual kinases have measurable preferences for particular residues at particular offsets from the acceptor. These preferences were first mapped using oriented peptide libraries,^2–3^ then assembled into curated motif atlases,^4^ and, most recently, characterized across the great majority of the kinome by systematic synthetic peptide profiling.^5^ These studies show how the peptide preferences of individual kinases contribute to broad phosphoproteome coverage across a family of selective PTM writers. In this model, the diversity of modified sequences depends on the range of writers and their cofactors, so an enzyme with little positional preference would be expected to produce limited spatial structure.

O-GlcNAc transferase (OGT), an essential glycosyltransferase with thousands of substrates, challenges this model. All metazoa, plants, and some fungi attach O-linked N-acetylglucosamine (O-GlcNAc) to serine and threonine (Ser/Thr), two residue types also targeted by phosphorylation PTMs. O-GlcNAc was first reported in lymphocytes in 1984 and localized to intracellular proteins by 1986.^6–7^ In mammals, a single gene encodes OGT, the enzyme that installs O-GlcNAc on nuclear and cytoplasmic proteins (**Figure 1A**).^8–11^ More than 10,000 human substrate proteins have been reported across heterogeneous experiments and orthogonal glycoproteomic platforms, spanning transcription, translation, transport and metabolism in soluble, intracellular proteins (primarily nucleocytoplasmic) (**Figure 1B**).^12–18^ Indeed, OGT might be the most promiscuous enzyme in humans, and yet it has only one catalytic site.^11^ Surprisingly, there is also no strong universal short consensus motif identified between its many substrates.^12^

**Figure 1.**
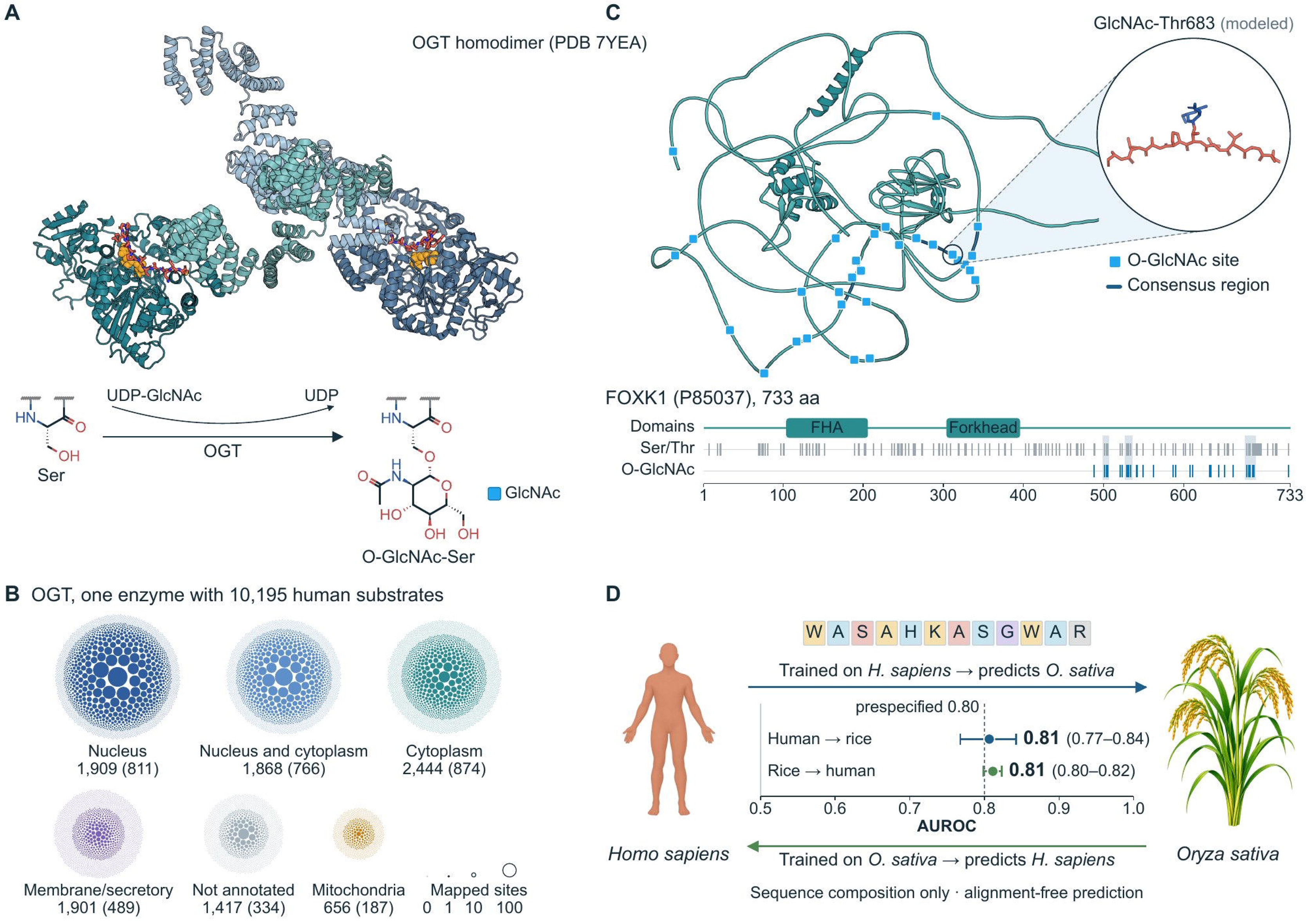
Molecular context and regional organization of O-GlcNAc modification. (A) OGT and the reaction it catalyzes. Top, full-length human OGT homodimer (PDB 7YEA, cryo-EM, 3.82 Å; residues 23–1039 of both protomers);^100^ an independent full-length dimer structure is PDB 7NTF.^101^ Pale shades, tetratricopeptide-repeat (TPR) superhelix; dark shades, catalytic domains; teal and slate distinguish the two protomers. 7YEA contains no ligands; UDP (gold) and the CKII-derived acceptor peptide (coral) are placed by superposing PDB 3PE4^19^ on the catalytic region of each protomer (Cα RMSD 1.1 Å over 504 atoms). Bottom, OGT transfers β-GlcNAc from UDP-GlcNAc to the side-chain oxygen of a serine (or threonine) residue, releasing UDP; wavy bonds mark the continuing polypeptide. The blue square is the Symbol Nomenclature for Glycans (SNFG) symbol for GlcNAc.^102–103^ (B) OGT, one enzyme with 10,195 human substrates. One dot per human protein in the O-GlcNAc Database (isoforms merged; accessed 4 June, 2026).^12,18^ Solid dots, the 3,461 proteins with validated mapped O-GlcNAc sites (12,411 sites; curated O-GlcNAcAtlas sites^32^ filtered and sequence-validated as in STAR Methods), dot area proportional to the number of sites; pale dots, the 6,734 proteins without a validated mapped site. Dots are grouped by UniProt-curated subcellular location (reviewed human entries, retrieved 17 November, 2026).^104^ Proteins annotated to both nucleus and cytoplasm are shown as a separate group; otherwise, by number of sites, the nucleus takes precedence, then mitochondria, cytoplasm, and membrane or secretory compartments; unreviewed entries (211) have no curated location and are shown as not annotated. Numbers give proteins per group and, in parentheses, those with validated mapped sites. (C) One example protein, human FOXK1 (UniProt P85037, 733 residues). Top, full-length AlphaFold model (AlphaFold Protein Structure Database entry AF-P85037-F1, model v6)^105–106^ with all 30 validated O-GlcNAc sites (blue squares) and the three consensus O-GlcNAc regions in navy (residues 501–505, 529–534 and 679–688). Only the FHA (residues 104–206) and forkhead (304–396) domains are predicted with confidence (pLDDT > 70); the remainder, including all three regions (pLDDT < 40), is disordered, so its three-dimensional path is illustrative. The inset enlarges Thr683 (residues 679–687 shown) with β-GlcNAc modeled by fitting the GlcNAc-Ser149 unit of PDB 5UN8 (chain E)^107^ onto the Thr683 N, Cα, Cβ and Oγ1 atoms (RMSD 0.41 Å); the peptide conformation and glycan position are a model. Bottom, residue track of the same protein: domains, all 126 serine/threonine residues and the 30 O-GlcNAc sites, with the three consensus regions shaded. (D) Regional sequence composition supports prediction across *Homo sapiens* and *Oryza sativa* without sequence alignment at prediction time. A model trained on human tiles predicts rice cluster regions^44^ with AUROC 0.81 (95% CI 0.77–0.84), and a model trained on rice predicts human with AUROC 0.81 (0.80–0.82); intervals are 2,000-draw protein bootstraps, and the dashed line marks the prespecified 0.80 transfer threshold (Figure 4A**; Table S5**). Arrows give the training-to-test direction; the letter tiles symbolize sequence composition as the only model input. Structures were rendered in PyMOL 3.1.0 and chemical structures drawn with RDKit 2026.09.1 (**Key resources table**).

Structurally, OGT’s N-terminal domain forms a superhelix of 13.5 tetratricopeptide-repeat (TPR) motifs, while its active site and TPR substrate channel impose measurable local sequence and conformational constraints on potential substrates.^10–11,19–22^ Therefore, OGT prefers disordered, compositionally biased target sequences. Chong, Nosella and colleagues established this preference directly, providing our starting point for a meta-analysis of regional composition.^23^ Under a model in which spatial organization follows local motif recognition and substrate accessibility, OGT modification would be expected to follow accessible serine and threonine residues roughly in proportion to opportunity. Clustering beyond that imposed by disorder and acceptor availability would then require an additional explanation. In this study, we observed the latter, and henceforth ran a series of tests to explain how OGT can recognize so many substrates yet produce robust, controlled protein glycosylation patterns.

In theory, a substrate itself could carry a physical or chemical signature region that makes it locally favorable for modification by a promiscuous PTM writer like the OGT. Such regional preferences could organize modification even when the enzyme has little positional sequence preference. Distributed modification arrays provide precedents for such regional regulation.^15,24–25^ Studies of intrinsically disordered regions distinguish two kinds of specificity.^24^ Sequence specificity operates through binding motifs and depends on the exact identity and order of residues. Chemical specificity instead reflects the chemistry of an entire region and depends on its composition.^24,26–27^ Disordered regions also exhibit molecular “grammar,” non-random compositions and non-random patterning that can persist despite weak alignment-level conservation.^24,28–31^ Because OGT modifies substrates across all metazoa and plants, as well as some fungi, O-GlcNAc provides an interesting system in which to test whether regional substrate chemistry predicts modification sites across a wide evolutionary range. An example of a regionally glycosylated protein is the half-disordered, half-folded protein FOXK1 (**Figure 1C**); FOXK1’s 30 reported O-GlcNAc sites cluster on the unstructured C-terminus but are completely absent from the unstructured N-terminus or the folded regions.^12^

More than 16,000 human O-GlcNAc sites have been reported.^12,18^ Using 12,491 unambiguously localized, sequence-validated sites,^32^ we defined 824 O-GlcNAc cluster regions in the human proteome (**Figure 1B**). We first tested whether clustering survived artifacts of site detection and reporting. We then asked whether regional composition predicted where clusters fall after accounting for disorder and acceptor availability, and what has been conserved across species. Our data indicate that the model predictions were not explained solely by protein-level permissiveness, but rather amino acid composition at O-GlcNAc acceptor sites. These regional compositions exceeded within-protein null expectations, regional serine/threonine capacity persisted despite mutational acceptor Ser/Thr turnover at exact aligned positions, and sequence-based prediction transferred between human and plant sequences without alignment in either direction (**Figure 1D**). These results identified regional substrate chemistry as a predictive property of O-GlcNAc regions across the tested animal and plant datasets. Our model suggests an additional layer of preference for promiscuous enzymes like OGT. These results also shed light on the evolution of this mysterious glycosyltransferase among all plants and animals, hinting at why such a promiscuous enzyme might have evolved to glycosylate the majority of the soluble proteome within our cells.

## Results

### O-GlcNAc sites self-cluster more strongly than phosphorylation sites on the same proteins

Previous site-mapping, proteome-mining and orthogonal chemoproteomic studies have established that O-GlcNAc sites can occur in groups within single substrates.^15–17,33–35^ We built on these observations by searching for potential consensus regions and quantifying self-clustering. An example protein sequence is CRTC3, which has grouped O-GlcNAc clusters shown alongside all S/T residues and all known phosphosites (**Figure 2A**). Intrigued by this specific patterning of O-GlcNAc clusters relative to the rest of the S/T sequence, we probed features of these regions for patterns.

**Figure 2.**
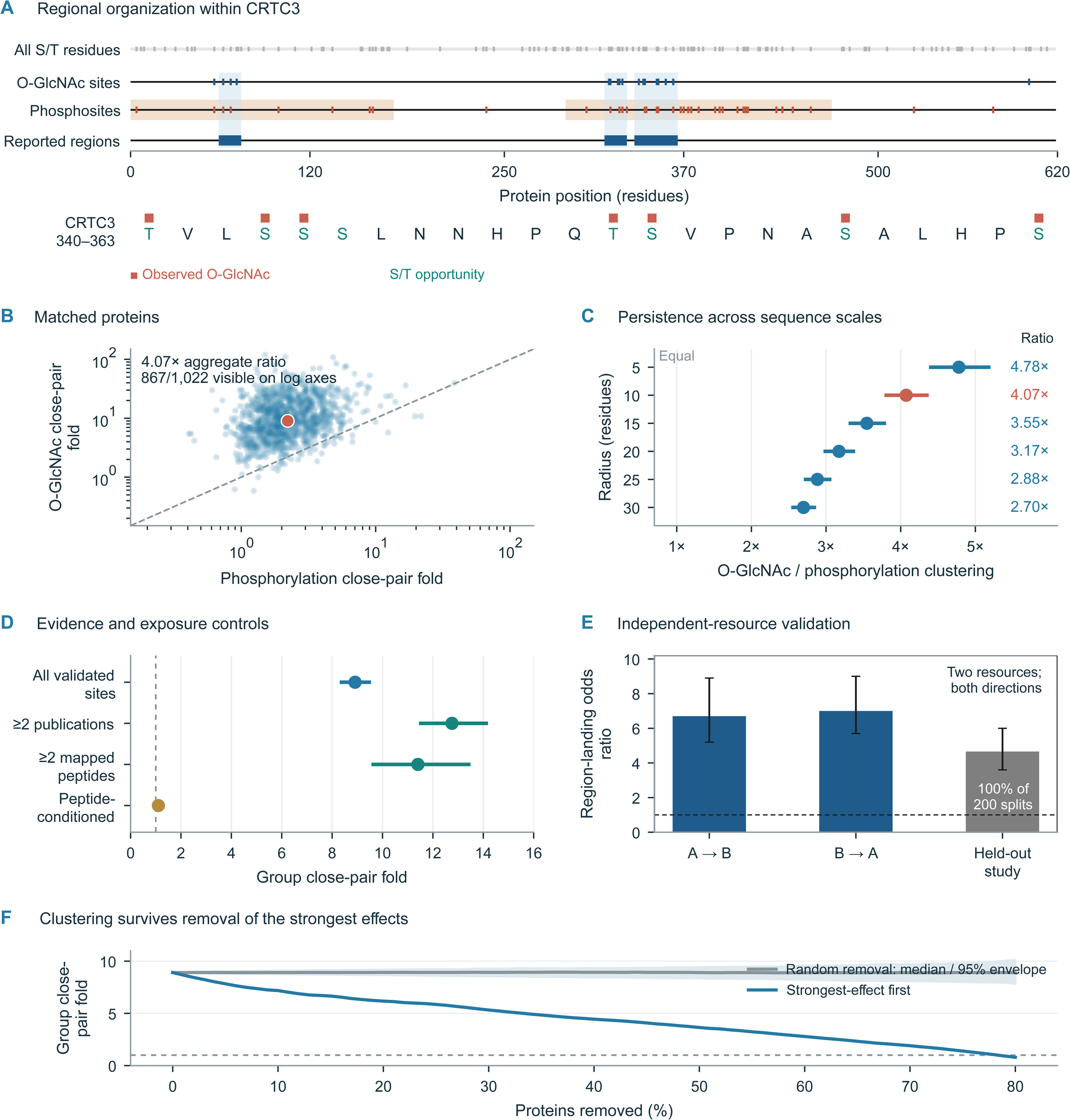
O-GlcNAc sites form regional clusters. (A) Construction of the consensus regional object, illustrated on the protein CRTC3. Tracks show the serine/threonine opportunity universe, validated O-GlcNAc sites, phosphosites and consensus regions. Within each protein, chains of at least three validated O-GlcNAc sites separated consecutively by no more than five residues define strict core sites. Core sites separated by no more than ten residues are then grouped, and the first and last core sites give the one-based, inclusive region boundaries. (B) Per-protein O-GlcNAc and phosphorylation close-pair folds at a radius of 10 residues for proteins carrying both marks. Logarithmic axes omit zero-fold values, leaving 867 of 1,022 matched proteins visible. The red point shows the ratio of protein-averaged observed and null fractions for each mark: 9.025 for O-GlcNAc and 2.216 for phosphorylation, yielding a ratio of 4.074 with a 95% whole-protein bootstrap interval of 3.805–4.351. (C) Sensitivity of the matched O-GlcNAc-to-phosphorylation ratio to all six radii from 5 to 30 residues, with 95% matched-protein bootstrap intervals. Coral identifies the primary radius of 10 residues. (D) Evidence and detection-bias sensitivities at the primary radius. Points show the protein group fold for all validated sites, sites supported by at least two independent publications, sites supported by at least two distinct exactly mapped peptides and proteins with a non-degenerate peptide-exposure-conditioned null. Whiskers show 95% whole-protein bootstrap intervals. Evidence-restricted populations differ in size and are not direct effect-size comparators. (E) Bidirectional landing of sites from one curated O-GlcNAc resource in regions defined from the other and held-out-study landing across 200 splits. Bars show odds ratios, and whiskers show 95% intervals where applicable. (F) Non-prespecified adversarial-deletion sensitivity analysis for the marginal O-GlcNAc group fold at radius 10. Proteins were ranked by observed-minus-null close-pair fraction and removed strongest first. The blue line recomputes the group fold after each deletion; the gray band is the 2.5th–97.5th percentile envelope from 500 deterministic random-removal orders using the same estimand. Also see: **Figure S1** and **Tables S1, S2 and S4**.

We defined a “consensus region” as the interval spanned by a locally dense chain of validated O-GlcNAc sites; these operational intervals have variable widths (**Figure S1C**). Within each protein, core sites were those in chains of at least three sites with consecutive sites no more than five residues apart. We also computed cores at nested gaps of 5, 8, 10, 12, and 15 residues and retained their intersection, but because a larger gap can only merge or extend chains, the optimal intersection was best defined as a five-residue “core.” The core O-GlcNAc sites no more than 10 residues apart were then joined, and the first and last core sites in each group set the boundaries of the inclusive region (cluster). The resulting 824 regions occurred on 477 proteins and contained 4,196 of all 12,491 currently validated O-GlcNAc sites. The catalog is supported by multiple publications,^15–17,33–35^ survives removal of the largest contributing study, agrees across segmentation methods and is not dominated by any one protein (**Figures S1A, S1B, S1D and S1E**). A *post hoc* grid that varied the strict gap, minimum site count and final grouping gap showed how catalog membership and size changed under alternative definitions (**Figure S1; Figures S2A and S2B; Table S1; Table S2; Table S3**).

We next compared self-clustering using validated site sets independently of the region definition. On the same proteins and residue types, O-GlcNAc self-clustering was 4.07-fold stronger than phosphorylation self-clustering (**Figure 2B**). The excess was greatest locally but remained greater than twofold at every tested spatial scale. Because the radius grid was revised during analysis, we treated the scale curve as a sensitivity analysis (**Figures 2B and 2C**; **Table S2**).

Several controls argue against proteomic detection bias as the source of this excess. Requiring sites to be supported by multiple publications or distinct mapped peptides strengthened rather than weakened the enrichment, with positive excess in more than 90% of eligible proteins (**Figure 2D**). A null that redrew sites only among residues with identical observed peptide exposure also retained local enrichment. Regions defined from separate resources recover one another in both directions, and held-out studies landed consistently in regions built from the remaining evidence. Restricting the opportunity universe to observed modified residues left the headline ratio essentially unchanged (**Figures 2D and 2E**; **Figure S1**; **Table S2**).

At the primary radius, 87% of qualifying proteins showed positive O-GlcNAc clustering excess, and a large majority remained positive at each tested scale. In a non-prespecified sensitivity analysis, removing the strongest half of proteins still left an O-GlcNAc group fold of 3.65-fold higher than null. The group fold fell below the null only after more than three quarters were removed (**Figure 2F**; **Table S2**).

### A compositional signature predicts cluster regions for O-GlcNAc PTMs

Cluster regions are disordered and serine/threonine-rich, properties already implicated in OGT target-sequence composition.^12,23^ We therefore asked whether composition beyond these properties could predict where O-GlcNAc sites fall on a protein’s sequence. We tiled region-bearing proteins and trained a gradient-boosted classifier under protein-grouped cross-validation, making every prediction on a held-out protein. The composition feature set described local amino acid chemistry but contained no serine/threonine or spacing term, which avoided bias by S/T residue density alone.

Because serine/threonine spacing defines the clusters, a spacing-based model could reproduce the region definition. We excluded geometry features and restricted evaluation to tiles with high disorder and acceptor density. Composition alone retained discrimination in this restricted stratum, with an area under the receiver operating characteristic curve (AUROC) of 0.745 compared with 0.797 for the full model (**Figure 3A**; **Table S2**).

**Figure 3.**
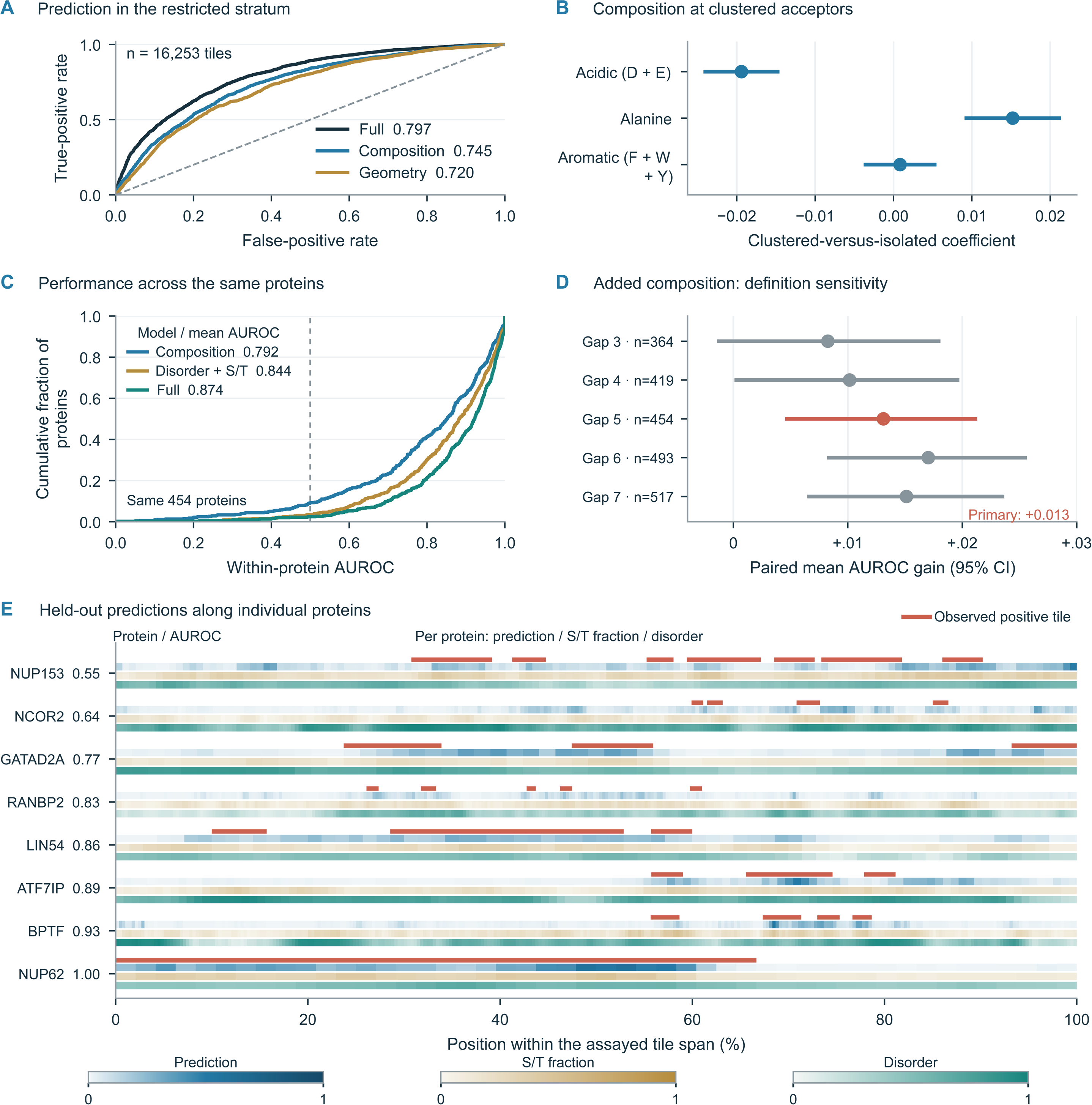
Regional composition localizes modification clusters. (A) Receiver operating characteristic curves for composition, geometry and full models on the same 16,253 tiles at or above the median of both disorder and serine/threonine fraction. This stratum is a restriction rather than exact matching. Composition features exclude serine/threonine density and spacing; the full model includes composition, geometry and disorder. (B) Site-level regression coefficients comparing clustered with isolated O-GlcNAc acceptors while adjusting for local disorder and serine/threonine fraction. Points show coefficients and whiskers show 95% protein-cluster-robust intervals. (C) Empirical cumulative distributions of within-protein held-out AUROC across the same 454 proteins containing both tile classes. Means are 0.792 for composition, 0.844 for disorder plus serine/threonine density, and 0.874 for the full model, which also includes geometry. (D) Paired mean within-protein AUROC gain from adding composition to disorder and serine/threonine density, excluding geometry features. Points and whiskers show means and 95% protein-bootstrap intervals for five core gaps, with at least three sites and a final grouping gap of 10. Coral identifies the primary definition: +0.0131 (95% CI 0.0047–0.0211). Protein cohorts differ across definitions, and the sensitivity analysis is post hoc. (E) Composition-only held-out tile scores, serine/threonine fraction, disorder and observed-positive tiles along eight exemplar proteins. Each assayed span is normalized to the same width. See also **Figure S2** and **Tables S2–S4**.

The signature was also visible around the individual O-GlcNAc S/T acceptor sites. After adjusting for local disorder and acceptor density, clustered acceptor regions were depleted of acidic residues and enriched for alanine relative to isolated/nonclustered O-GlcNAc acceptor sites (**Figure 3B**). Aromatic residues showed no cluster-specific effect. This null result indicated that aromatic depletion is associated more generally with OGT target composition and disordered regions,^23,29^ but it did not distinguish cluster regions from the rest of the same protein. Because both groups were OGT substrates, this comparison held the enzyme’s intrinsic preference constant by its construction (**Table S2**).

### Regional signatures localized O-GlcNAc clusters within individual proteins

A between-protein classifier could simply act to identify long, disordered, serine-rich proteins without identifying the stretches that carry O-GlcNAc clusters. We therefore tested whether sequence composition predicted cluster locations within individual proteins to control for this possibility.

For held-out sequences, the composition-only model distinguished cluster-bearing from background stretches within the same protein with a macro-averaged AUROC of 0.792 (**Figures 3C and 3E**). The model contained no disorder term, serine/threonine-density term, or spacing feature, instead relying on regional composition. Disorder and acceptor density alone yielded a mean within-protein AUROC of 0.844. Adding composition to those covariates, without geometry features, produced a paired mean gain of 0.0131 (95% protein-bootstrap CI 0.0047–0.0211). The full model, which additionally includes geometry, reached 0.874. Composition-only localization and this adjusted gain remained stable across the post hoc region-definition grid (**Figures 3C and 3D; Figures S2C and S2D; Table S2; Table S3; Table S4**).

Predictions came from folds grouped by protein accession number. No tile was therefore scored by a model that had seen another tile from the same protein. We also macro-averaged the per-protein values, preventing long, region-rich proteins from dominating the estimate. That also meant that all negative and positive tiles came from the same protein. This internal comparison held length, overall disorder, overall serine/threonine content, subcellular localization, and abundance constant without matching, which is what makes the within-protein predictions the strongest evidence here that regional composition predicts O-GlcNAc localization: a signature limited to protein-level permissiveness would not identify the cluster-bearing stretches within a protein.

### Intracellular O-GlcNAc cluster regions have the composition of mucin-type glycan brushes

Cluster regions are dominated by serine, threonine and proline, contain almost no aromatic residues, and place acceptors unusually close together. This regional signature was enriched 1.95-fold over disordered regions from the same proteins. Strikingly, this signature that we found on primarily intracellular, soluble proteins (**Figure 1C**) resembled the compositional grammar of mucin proteins on the cell surface.^36–37^ Mucins are extracellular membrane glycoproteins that contain tandem-repeat domains rich in PTS residues that are also glycosylated in dense clusters by O-linked N-acetylgalactosamine transferases (GALNT proteins) (**Table S2**).^36–38^ Mucins comprise a major part of the glycocalyx, forming a thick barrier between cells and their environment. These mucins prevent bacterial adhesion or autoimmunity.^36–37^ The surprise to us was that mucins are essentially all extracellular membrane-bound proteins, whereas O-GlcNAc glycoproteins are nearly all intracellular soluble proteins. An intriguing idea is that OGT colonized “intracellular mucin” sites for conserved recognition and functions, such as preventing unwanted protein aggregation or interactions at “sticky” protein regions by adding clusters of O-GlcNAc, which may increase solubility of these regions.

A mean acceptor spacing of roughly two residues is consistent with mucin-like glycosylation geometry, where grafted sugars can extend the backbone and increase chain dimensions.^36–42^ The absence of aromatics and abundance of proline are also consistent with an expanded conformational ensemble, but do not prove one. Proteome-scale prediction and experimental linker studies independently associate aromatic content with compaction, whereas proline-rich or highly charged sequences favor expansion.^41^ Although the classifier recovers an architecture used for dense O-glycosylation, intracellular O-GlcNAc modification differs from the O-GalNAc glycosylation of extracellular mucins by the GALNTs.^36–40^ Testing the hypothesis that OGT functions as an intracellular mucin-like transferase requires extensive experimental validation, but the regions align with OGT’s functions as metabolic sensor^14^ as well as its roles in preventing protein misfolding and aggregation.^42^

### Regional features support prediction across species

We asked whether regional sequence features persist across species when individual acceptor positions differ. We assessed serine/threonine availability in ortholog alignments, sequence-model transfer, and conservation relative to within-protein nulls.

Using orthologous alignments, we compared serine/threonine availability at the exact column of a human O-GlcNAc site with availability in a neighborhood corresponding to ±5 human residues. We evaluated mouse (*Mus musculus*), rat (*Rattus norvegicus*), zebrafish (*Danio rerio*), fruit fly (*Drosophila melanogaster*), and roundworm (*Caenorhabditis elegans*) (**Figures 4B and 4C**). In worms, the exact-column alignment availability was 0.239 and local availability was 0.641 across 40 proteins, with a paired difference of 0.402 (95% CI 0.321– 0.484). These measures describe amino-acid availability, not demonstrated conservation of O-GlcNAc modification. A wider window offered more opportunities to retain an acceptor, so the difference alone does not establish selection (**Table S2**).

**Figure 4.**
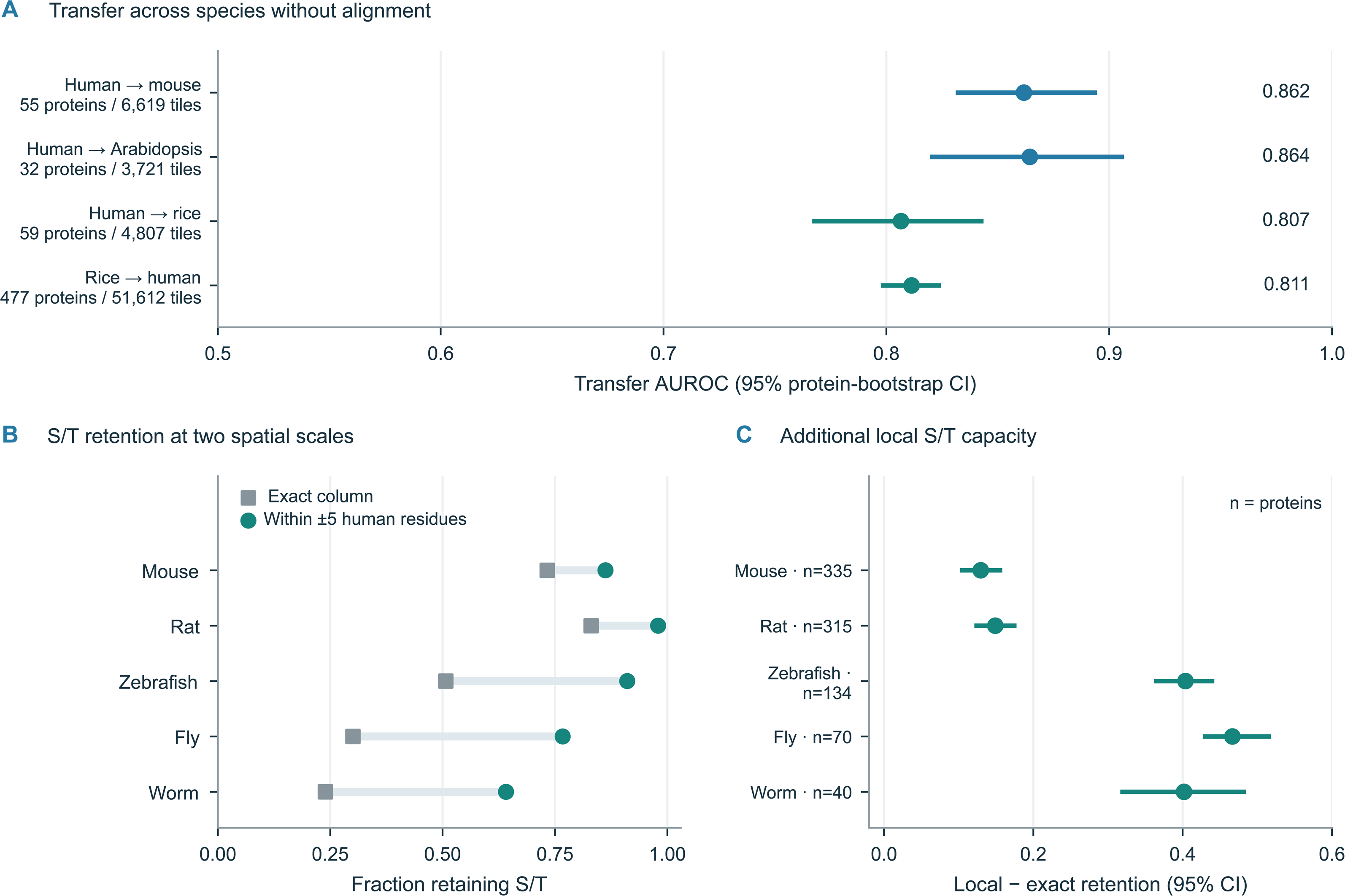
Prediction transfers across species while local serine/threonine availability persists. (A) Alignment-free transfer from human to gene-disjoint mouse proteins, *Arabidopsis,* and rice (*Oryza*), and reciprocal transfer from rice to human. Points show AUROC and whiskers show 95% whole-protein bootstrap intervals; protein and tile counts are displayed. The dashed line marks the prespecified 0.80 benchmark. (B) Fraction of aligned human O-GlcNAc anchors with serine or threonine at the exact ortholog column or in a neighborhood corresponding to ±5 human residues. Lines connect the two availability measures within each species. (C) Paired local-minus-exact availability differences, with 95% whole-protein bootstrap intervals and species-specific protein counts. See also **Figure S3** and **Tables S2 and S5**.

We next tested transfer between distant evolutionary orthologs using sequence composition alone (which included regional composition), with no forced alignment, disorder prediction, or annotation prior to or available at prediction time. Notably, this human-trained model was not trained on the watercress plant (*Arabidopsis thaliana*) or the rice plant (*Oryza sativa*) O-GlcNAcomes. A human-trained model met the prespecified transfer threshold for gene-disjoint mouse proteins and independently mapped *Arabidopsis* and *Oryza* datasets.^43–44^ Plant genetic studies and independent invertebrate site maps show that O-GlcNAc modification itself extends beyond mammals.^16–17,45–48^ The reciprocal rice-to-human model also succeeded (**Figure 4A**). The signature transferred in both directions across an animal–plant divergence,^49^ and composition added information beyond serine/threonine geometry at each evolutionary distance tested (**Table S5**).

Composition and modified position were measured with different vector representations on different metric scales, so we tested each against its own within-protein null rather than ranking one against the other. Every composition metric exceeded its null expectation, as did the modified-position metric (**Figures S3A–S3C; Table S2**).

Other conservation analyses gave more limited comparisons between species than the regional signatures, however. The reduced introduction of acidic and aromatic residues was only marginal in mammals and was not supported across all orthologs (notably plants). A projected-window analysis suggested strong mouse-site landing but rested on relatively sparse events in the proteomic data, whereas a more conservative alignment-free scanner is compatible with the null. These analyses estimated different quantities; the central inference rests on transfer and null-calibrated conservation, not on this pair (**Figures S3D and S3E; Table S2; Table S5**). These results suggest that OGT evolutionary homologs and their substrates might differ slightly, such as small mutations in the OGT active site that permit vs. exclude acidic residues, but the most strongly conserved predictor of OGT activity was still regional clusters rather than individual acceptor sites themselves.

### Phosphorylation clusters less and overlaps O-GlcNAc about as often as shared opportunity predicts

O-GlcNAc and phosphorylation both modify serine and threonine, a shared acceptor chemistry that motivated an early original “yin–yang” model of same-site O-GlcNAc/phospho exclusion and nearby-site competition.^50^ The term “crosstalk” for O-GlcNAc and phospho PTMs at nearby sites has since expanded beyond same-site competition to include local inhibition between kinases and OGT, cooperative modification biases, the regulation of co-writers and eraser proteins, and signal pathway-level effects.^51–58^ To further characterize whether OGT’s regional composition and local grammer preferences are shared by other PTM writers, including kinases that also modify Ser/Thr, we expanded our analysis to other PTMs. We compared the spatial distributions of O-GlcNAc and phosphorylation, distinguishing reciprocal occupancy from these other forms of crosstalk. Lysine acetylation (acetyl K) and lysine ubiquitination (ubiq K) were secondary comparators, which served as controls because they occupy the amine of lysine rather than the alcohols of serine/threonine.

The modifications differed in their distributions of per-protein clustering excess, measured as the observed minus expected close-pair fraction at radius 10 (**Figure 5A**). O-GlcNAc showed the largest excess among the four modifications. Separate matched fold contrasts also supported stronger O-GlcNAc clustering (**Table S2**). The displayed PTM populations differ, and the lysine comparisons remain secondary because lysine opportunity geometry differs from that of serine and threonine.

**Figure 5.**
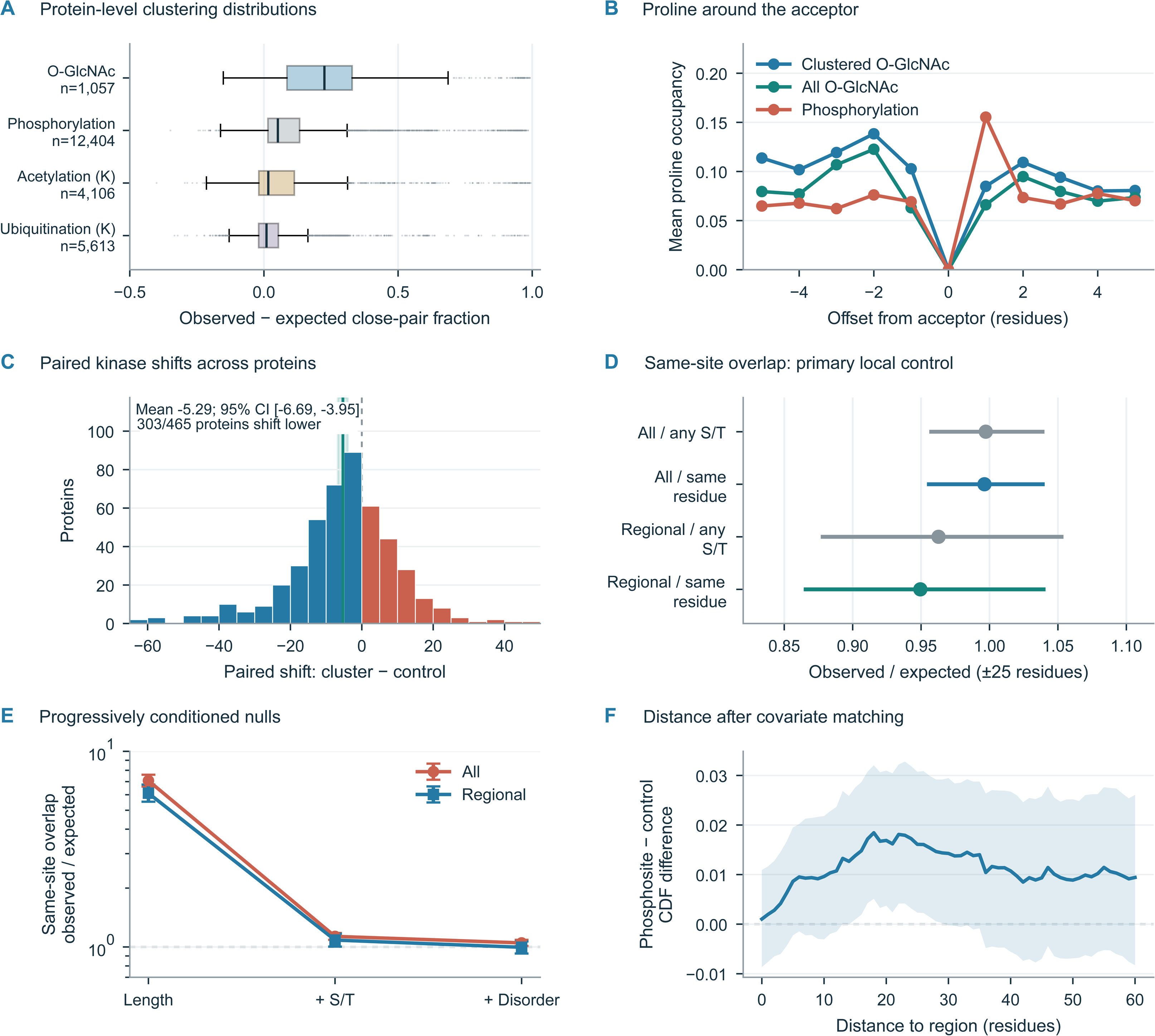
Local opportunity accounts for much of the PTM overlap. (A) Distributions of per-protein observed-minus-expected close-pair fractions at radius 10 for O-GlcNAc, serine/threonine phosphorylation, lysine acetylation and lysine ubiquitination. Boxes show medians and interquartile ranges; whiskers extend to the most extreme observation within 1.5 interquartile ranges, and dots show outliers. Counts indicate qualifying proteins for each PTM. Cohorts differ, and each PTM uses its own eligible-residue opportunity universe. (B) Protein-averaged proline occupancy around O-GlcNAc and phosphoserine/phosphothreonine acceptors. (C) Distribution of paired per-protein differences in the number of kinases scoring above the 90th percentile for cluster acceptors versus same-protein controls matched on local disorder and serine/threonine density. All 465 proteins are represented; the mean difference is −5.29 kinases (95% whole-protein bootstrap CI −6.69 to −3.95). (D) Four primary ±25-residue local same-site co-occurrence contrasts: all O-GlcNAc sites or the regional subset, with or without residue-identity matching. Points show observed-to-expected ratios and whiskers show 95% whole-protein bootstrap intervals. All twelve window and matching configurations appear in Figure S4C. (E) Nested null progression. N0 redistributes phosphosites over all residues, N1 restricts the pool to serine and threonine, and N2 also preserves the observed phosphosite disorder profile within each protein. (F) Difference between cumulative distance-to-region distributions for phosphosites and matched non-phosphorylated serine/threonine controls, with 95% protein-bootstrap intervals. See also **Figure S4** and **Table S2**.

The positional distributions also differed. Phosphorylation showed a sharply asymmetric proline preference immediately after the acceptor, whereas O-GlcNAc showed a slight symmetric proline enrichment without a comparable positional peak (**Figure 5B**). Across 465 proteins, cluster acceptors had a mean of 5.29 fewer high-scoring kinases than same-protein matched controls (95% CI −6.69 to −3.95 for cluster minus control; **Figure 5C**). The paired shifts varied substantially among proteins. Family summaries describe shifts in individual kinase scores, rather than family-level significance (**Figures S4A and S4B**). The difference was modest relative to the 309-kinase panel. It therefore suggests a stronger kinase preference to phosphorylate an S/T just before a proline kink as a more targeted site-level selection, rather than OGT, which acts at region-level selection.

In terms of PTM crosstalk, O-GlcNAc and phosphorylation overlapped extensively despite these differences. More than half of O-GlcNAc regions overlap a phosphorylation-dense region, and roughly one quarter of O-GlcNAc sites share an exact phosphosite coordinate (**Table S2**) (see **Figure 2A** for example). A recent network-scale map likewise found extensive exact and proximal overlap and treated those events as candidates for crosstalk.^59^ Biochemical studies establish several mechanisms at these overlapping sites and regions. Selected systems such as δ-lactoferrin and tau show reciprocal or neighborhood-specific effects.^60–62^ Other substrates show same-molecule coexistence and cooperative effects,^57–58,63^ while enzymes such as GSK3β participate in pathway-level regulation where a PTM on GSK3β biases its activity to a subset of substrates.^64^

Although same-site co-occurrence was frequent, it was essentially identical to expectation under the primary local, residue-matched comparison. Nearly every window and matching sensitivity included the null prediction. The only exception appeared under the loosest residue-matched window, where local density was least well controlled (**Figure 5D; Figure S4C**).

Successively conditioning the null on substrate properties accounted for the apparent enrichment. The signal fell from roughly sevenfold under a length-only null to near unity after conditioning on acceptor availability and disorder. Within the region object, the fully conditioned estimate was indistinguishable from 1. The distance-profile difference between phosphosites and matched non-phosphorylated residues was small, with intervals that often included zero. Trinidad and colleagues previously found that, although both marks favor disordered regions on proteins in the murine synapse, their relative locations are close to random within co-modified proteins.^35^ Our analysis generalized this insight to a larger, multi-study human catalog and explicitly showed where the apparent signal disappeared because the null incorporated acceptor chemistry, disorder, and local opportunity (**Figures 5E and 5F**). Therefore, despite strong co-occupancy of O-GlcNAc in target sites of phosphorylation, our model did not identify any significant method of crosstalk.

Phospho/O-GlcNAc competition is dynamic and stoichiometric. A challenge in crosstalk analysis is reliance on the kinome and O-GlcNAcome databases themselves, which are static catalogs of proteins and their PTM. Also, analyses do not always look for both O-GlcNAc and phosphosites, but rather choose either type of modification to enrich (like metabolic labeling for O-GlcNAc enrichment^15^ vs. titanium dioxide beads for phospho enrichment).^51–55^ Experiments that measure each type of PTM at a given cellular state are still rare, so our meta-analysis of all phospho vs. O-GlcNAc sites like was not able to identify or test competition directly. Shared local opportunity accounted for most of the proteome-scale co-occurrence enrichment, limiting its use as evidence of pervasive reciprocal occupancy. Directly measured residue- or neighborhood-specific crosstalk, including the δ-lactoferrin Ser10 site and the tau S400/S404 sites, rests on biochemistry rather than co-occurrence statistics.^53–55^ CREB1 and GSK3β illustrate functional or pathway-level crosstalk but are not equally clean demonstrations of reciprocal same-site occupancy.^60–64^ Our model localized O-GlcNAc sites to overlapping regions of phosphorylation, but clearly showed that OGT uses different recognition patterns in its substrates than the kinase family. With over 500 kinases in humans, each with distinct recognition patterns, these data further support the hypothesis that OGT evolved to use regional compositional recognition patterns rather than the evolution of thousands of O-GlcNAc acceptor sites across the animal and plant genome.

### FG nucleoporins are enriched in the region catalog, and regional features improve held-out prediction

As a biological case study, we examined phenylalanine-glycine (FG) nucleoporins, which form the nuclear pore complex to allow protein shuggling between cytoplasm and nucleus. The nucleoporins were the only functional category (by gene ontology) whose enrichment in the region catalog survived opportunity matching, and the enrichment also survived covariate adjustment; apparent enrichments for other categories tracked disorder content more closely (**Table S2**). Eight of the ten nucleoporins contained consensus regions, comprising 67 regions in total (**Figure 6A**). This case study describes observed catalog membership rather than recovery by our scanner algorithm. Interestingly, the nucleoporins of the nuclear pore complex were the first O-GlcNAc-bearing proteins ever discovered, in 1987.^65–68^ Nuclear pore glycosylation is central to nuclear-pore barrier architecture, and subsequent work links nucleoporin O-GlcNAc to pore integrity and transport of substrate proteins (**Figure 6A**).^67–72^ Functionally, O-GlcNAc glycosylation of these proteins is thought to be essential to prevent protein aggregation with or in the pore complex itself, further supporting a hypothesis that OGT acts to find and glycosylate otherwise aggregation-prone regions to increase solubility.^71^

**Figure 6.**
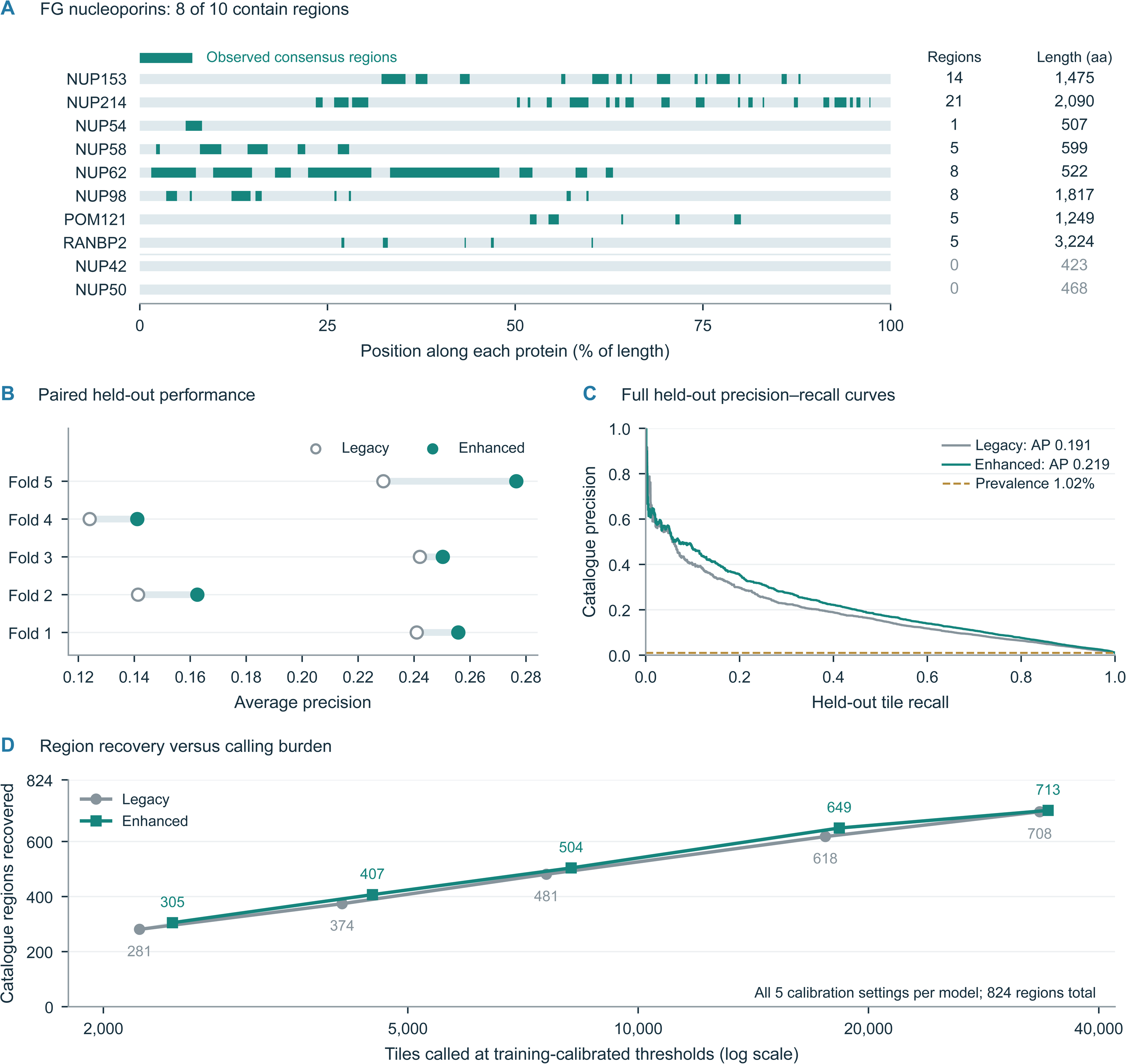
Catalog case study and internally held-out scanner performance. (A) Consensus regions on ten phenylalanine-glycine nucleoporins. Each track spans 0–100% of its own protein length; actual lengths and region counts are shown beside the tracks. Sixty-seven observed regions occur on eight proteins. (B) Paired legacy and enhanced average precision in each of five protein-grouped outer folds. (C) Complete precision–recall curves from 314,040 held-out tile predictions across 3,535 proteins, including 3,196 catalog-positive tiles. Pooled average precision is 0.191 for the legacy model and 0.219 for the enhanced model; the dashed line shows the 1.02% positive-label prevalence. (D) Catalog regions recovered versus tiles called at five thresholds calibrated from training-partition negatives. Connectors pair calibration settings rather than equal calling budgets; the enhanced model makes more calls at each setting. See **Table S5**.

We also evaluated the predictive OGT regional signature as a standalone predictor using nested cross-validation grouped by protein. The enhanced model improved average precision in all five outer folds (**Figure 6B**). Pooled average precision increased from 0.191 to 0.219 across 314,040 held-out tiles, of which 3,196 were catalog-positive (1.02%; **Figure 6C**). At the 90th-percentile threshold calibrated from training-partition negatives, the enhanced model recovered 713 of 824 regions. Across five calibration settings, the enhanced model also called more tiles; the paired settings therefore do not compare region recovery at equal calling budgets (**Figure 6D**; Table S5). Precision–recall summaries are especially informative under class imbalance,^73–74^ but the catalog remains incomplete, and unlabeled tiles were not verified biological negatives.^15–17,33,75–78^ We therefore interpreted this result as internal validation of a ranking function.

## Discussion

Across evolution, regional substrate composition predicts the spatial organization of the O-GlcNAc modification landscape. The singly enzyme that adds O-GlcNAc, the OGT, has one catalytic site and thousands of reported substrates, yet lacks a strong universal short consensus.^8–15,19–23,79^ O-GlcNAc was nevertheless the most strongly self-clustered of the four protein post-translational modifications we measured (acetylation, O-GlcNAc, phosphorylation, and ubiqutinylation). Composition alone identified which stretch of a protein carried an O-GlcNAc cluster, which obtained a small positive gain after disorder and acceptor density were included explicitly. The within-protein result identified a predictive substrate property that complements the active-site and extended N-terminal domain-mediated recognition already established for OGT, without demonstrating its mechanistic role.^10–11,19–22,79–82^

Regional substrate preferences could allow a broadly acting enzyme like OGT to produce spatially clustered modification without a strong positional motif. Distributed PTM arrays provide independent precedents for such regional regulation.^24–25^ Substrate chemistry, scaffolds and multistep recognition can contribute specificity beyond the intrinsic preferences of catalytic enzymes.^83–86^ Other broadly acting enzymes also act on large substrate sets: casein kinase 2 has more than 300 cataloged substrates and may contribute to the phosphoproteome more than any other single kinase.^87^ Similarly, protein kinase A phosphorylates a wide range of physiological substrates,^88^ and protein phosphatase 1, which catalyzes most eukaryotic protein dephosphorylation, reaches its substrates through nearly 200 interacting proteins.^89^ However, even these promiscuous enzymes pale in comparison to OGT’s ca. 10,000 protein substrates (in humans). A regional model considers the local chemistry of modified stretches as well as their individual recognition motifs. Because a compositional address in a disordered segment need not preserve every residue position, it may also tolerate mutation more readily,^24,30–31,90–93^ agreeing with our analysis of OGT substrates in 6 animals and plants.

A regional code should also leave a characteristic evolutionary signature. Exact sites are vulnerable to single substitutions and can turn over, whereas distributed features of disordered regions can remain constrained despite extensive residue-level divergence.^30–31,90–93^ Our results with OGT followed that pattern. Serine/threonine availability was higher within a local window than at the exact aligned column, the compositional model transfers between human and rice without alignment in either direction, and both composition and acceptor position exceeded their respective within-protein nulls, consistent with constraint on both properties (**Figure 4; Figure S3**). Although none of these sequence-based results establish a conserved mechanism of OGT recognition, together they illustrate how alignment-level divergence in disordered regions can obscure conservation of distributed molecular features.^30–31,90–93^

We compared our regional composition algorithm against the human phospho-S/T, acetyl-lysine, and ubiquitinyl-lysine landscapes, and found that O-GlcNAc forms clustered PTM regions much more strongly (>4-fold) than these other widespread PTMs. Additional analysis revealed a tighter local signature for kinases than for OGT, indicating that the “site” is more importantly conserved than the “region.” Acetylation and ubiquitination self-clustered less strongly than O-GlcNAc, but we noted that their opportunity geometry differs on lysine vs. S/T, and we have not tested their within-protein localization or evolutionary transfer. Ubiquitin writers can also generate organized multisite output through adaptor-dependent processivity, further showing why the number of catalytic enzymes alone is not an adequate comparator.^85–86^ The regional preferences of O-GlcNAc clusters further supported our evolutionary ortholog comparison that revealed that OGT substrates often shifted slightly as individual S/T acceptor sites mutated across orthologs, but that clustered regions were strongly conserved.

We looked for phospho/O-GlcNAc crosstalk, as has been hypothesized as a yin–yang model.^50,56^ Alternative modification of a single hydroxyl is chemically exclusive, and site-resolved experiments establish regulated alternative states on selected substrates. Nearby marks can also inhibit one another in a sequence- and kinase-dependent manner.^52,60–62^ Recent proteome-scale maps report extensive same-site and proximal overlap, identifying candidates for crosstalk.^15,59^ Trinidad and colleagues show that, although both marks favor disordered regions at the murine synapse, their relative locations are close to random within co-modified proteins.^35^ In our larger human analysis, same-site occupancy matched the local residue-matched controls, and the apparent enrichment disappeared once the null incorporated acceptor chemistry, disorder, and local opportunity parameters. Direct competition is established biochemically in specific systems, and catalog overlap cannot estimate how prevalent it is across the proteome (**Figure 5; Figure S4**). Crosstalk is therefore broader than reciprocal occupancy, and its direction and mechanism depend on molecular context.

In terms of a meta-analysis of these regional signatures, the most striking finding was that O-GlcNAc regional patterns were most similar to mucin glycosite patterns. The mucin analogy suggests similar functions in different cellular spaces. Dense O-glycosylation lets mucins act as a ‘cellular nonstick’ coating,^37^ and O-GlcNAc on tau, α-synuclein and other proteins acts as a ‘molecular Teflon’ that blocks protein aggregation.^94–96^ Clustered O-GlcNAc may therefore serve inside the cell the role that mucin glycans serve outside it. The FG nucleoporins close that potential circle: the nucleoporins were the first O-GlcNAc-bearing proteins discovered,^65–68^ and eight of the ten carry consensus regions (**Figure 6A**) whose O-GlcNAc clusters facilitate the passage of proteins through the ‘nonstick’ lining of the nuclear pore complex.^71^

For a prototypical protein PTM, phosphorylation, the human kinome distributes intrinsic peptide specificity across over 500 enzymes.^1–5^ On the other extreme, O-GlcNAc, installed by an enzyme with one catalytic site and no strong universal consensus, nonetheless is the predictable O-GlcNAc glycosylation of ca. 10,000 human proteins. Across these diverse protein sequences, OGT installs strong regional clusters, and sequence-based prediction of those clusters transfers across the animal–plant divergence despite mutational turnover at individual acceptor positions.^24,91–93^ The next step is to test how this regional substrate chemistry contributes to OGT recognition alongside the enzyme’s established structural recognition elements.^10–11,19–22,79–82^ In the meantime, our analysis of what is potentially the most promiscuous protein-modifying enzyme hints at some of the mysteries of O-GlcNAc glycosylation in cells, which adorn the majority of our soluble proteome.

## Limitations of the study

Our models were primarily trained on bottom-up proteomics datasets obtained from digested peptides enriched for one type of PTM at a time, since that is the available data in PhosphoSitePlus^97^ and the O-GlcNAc databank.^12^ Peptide-scale co-detection remains the most substantive data limitation for our central clustering result. O-GlcNAc site mapping and localization depend strongly on peptide-level fragmentation, identification and probabilistic site assignment.^15,33,75–76^ The primary clustering scale, region-calling gap and censorship radius can all fall within the span of a tryptic peptide. However, independent-publication and independent-peptide restrictions preserve the enrichment, and the peptide-exposure-conditioned null retained a smaller residual after controlling exactly for observed peptide coverage (**Figure 2D; Figure S1; Table S2**). Residual detection bias remains possible because coverage strata are reconstructed from a heterogeneous published catalog rather than measured prospectively under one detection protocol. However, limitations in top-down proteomics preclude a holistic analysis until methods improve for high-throughput full-protein PTM assignments.

The site catalogs do not preserve the history of modification at each position, so sequence reconstruction cannot identify which modification (O-GlcNAc vs. phospho) occurred first. Annotation for both marks is also mass-spectrometry-derived and literature-curated, with heterogeneous localization criteria and partly overlapping source publications.^12,15–17,32–33,35,75–76,97–98^ Shared PTM ascertainment could inflate observed same-site co-occurrence and, if present, would bias the observed-to-expected ratio upward. Missing annotation creates a related limitation because absence of annotation is not absence of modification. Regions without ortholog site annotation contribute zero rather than missing in the positional-conservation arm; this treatment is conservative but not neutral.^77–78^ Improvements in proteomics sensitivity will continue to shrink that gap, as will the expansion of the number of labs studying O-GlcNAc across the globe.

Region boundaries depend on the operational five- and ten-residue regional rules, neither of which identifies a structural or biological boundary, and single-linkage grouping imposes no length cap. The post hoc parameter grid shows stable composition-only localization, but catalog membership changes under stricter minimum-site requirements, and the adjusted compositional increment was modest. Lysine comparisons are secondary because lysine opportunity geometry differs from that of serine and threonine. All four modifications self-cluster; the weaker acetylation and ubiquitination effects do not identify the mechanism responsible for the O-GlcNAc pattern. The kinome difference is modest, the reduced introduction of acidic and aromatic residues is marginal in mammals and unsupported across all orthologs, and the residual same-site effect is negligible (**Figure 5**; **Figure 4; Figure S2; Figure S3; Figure S4; Table S2**). Precision also declined with divergence because ortholog coverage fell sharply and the deepest comparisons carried wide intervals.

The compositional results described substrate properties without establishing their functional consequences, phase separation, or disease mechanisms. Generalization to other promiscuous writers requires the within-protein and cross-species tests described above. Proteome-wide scanner predictions also require experimental validation before the proteins can be identified as O-GlcNAc substrates. These analyses were sequence-based: no experiment here tests whether regional substrate chemistry contributes to OGT recognition. We plan to investigate how OGT structure, binding partners, and other parameters enable this regional recognition in a separate study, but these methods fall beyond the scope of this report.

## Resource availability

### Lead contact

Further information and requests for resources should be directed to Charlie Fehl.

### Materials availability

This study did not generate new unique reagents or physical materials.

### Data and code availability

- This paper analyzes existing, publicly available data. Their sources, versions, and identifiers are listed in the key resources table and **Table S1**. Three inputs derived from third-party resources are archived at Zenodo under CC BY-NC-SA 4.0 (https://doi.org/10.5281/zenodo.23330269), and the consensus region object analyzed here has SHA-256 hash fe455248ac4b41db6a508e467d3081c131755e0e0ad358fb4dc630b3adf21438.
- ^•^ All original code has been deposited at Zenodo (https://doi.org/10.5281/zenodo.24383601; release v1.1.2 of https://github.com/filiprumenovski/sweet-spots, commit cf9eb75eabb184df15b4e94afd8e682f1c4967f4) and is publicly available as of the date of publication. Running ./reproduce from a fresh copy installs the pinned software environment, downloads and verifies the inputs, reruns the complete workflow and audits the reported results against the archived values, in line with FAIR principles.^99^
- Any additional information required to reanalyze the data reported in this paper is available from the lead contact upon request.

## Supporting information

Key Resources Table

Code and Data Access

## Acknowledgments

This work was supported by the National Institute of General Medical Sciences of the National Institutes of Health under award number R35GM142637 and by the National Science Foundation under award number CHE-2235508 (to C.F.). We gratefully acknowledge the David and Beverly Rorabacher Award in Quantitative Analytical Chemistry and the Undergraduate Research Opportunity Program (UROP), both at Wayne State University (to F.R.).

## Author contributions

Conceptualization, F.R. and C.F.; methodology, F.R.; software, F.R.; formal analysis, F.R.; data curation, F.R.; visualization, F.R.; writing – original draft, F.R.; writing – review & editing, F.R. and C.F.; supervision, C.F.; funding acquisition, C.F.

## Declaration of generative AI and AI-assisted technologies in the manuscript preparation process

During the preparation of this work, the authors used generative AI tools, including Claude (Anthropic), to write and debug analysis, figure-generation code, and to edit the manuscript text. After using these tools, the authors thoroughly reviewed and edited the content, statistical tests, code, figures, and tables, and take full responsibility for the data and interpretations presented here.

## STAR Methods

### Key resources table

The datasets, deposited objects, software and algorithms required to reproduce the analyses are listed in the accompanying Key Resources Table.

### Experimental model and study participant details

Not applicable. This study reanalyzes public human and comparative proteomic and sequence resources and includes no newly recruited participants, experimental animals or cell lines.

## Method details

### Common inputs and filters

We obtained canonical human sequences from a UniProt reference-proteome table,^104^ filtered them to taxon 9606 and canonical isoforms, and deduplicated them by accession, yielding 20,329 sequences. We obtained O-GlcNAc sites from the curated human O-GlcNAcome atlas,^12,32^ and filtered them to human serine or threonine acceptors. Phosphorylation sites came from the PhosphoSitePlus® (www.phosphosite.org) release of 16 February 2024 (PSP_v6-7-4), distributed under CC BY-NC-SA 3.0 before PhosphoSitePlus moved to a formal license agreement.^97,108^ Lysine acetylation and ubiquitination sites came from dbPTM. The deposited raw dbPTM files do not retain enough metadata to identify their exact release.^98,109^ We unified these records and filtered them to taxon 9606, non-ambiguous assignments, and the relevant modification and residue types, excluding phosphotyrosine throughout. We coerced positions to numeric values and dropped unparseable rows. We validated every site against the reference sequence and retained it only if the position lay within the sequence and the residue at that position matched the reported residue. IUPred3 provided per-residue disorder scores;^110^ 99.48% of 4,384 scored proteins were covered at full length and 23 were covered partially. We retrieved orthologs through OMA^111^ and used MAFFT with --auto --quiet^112^ to generate one precomputed multiple-sequence alignment per human accession for mouse (10090), rat (10116), zebrafish (7955), fly (7227) and worm (6239). The exact MAFFT binary version used was not recorded. Unless a per-analysis offset is noted, the seed is 42 throughout (Table S1).

The site sources are asymmetric. O-GlcNAc sites come from a curated atlas filtered on a species string; every other modification comes from a unified table filtered on a taxon identifier and an ambiguity flag. The O-GlcNAc-versus-phosphorylation comparison differs by an order of magnitude in curation depth, 12,491 against 182,760 sites, and the sources do not use harmonized localization criteria. This asymmetry has effects in directions that we cannot fully characterise.

### Consensus region definition

All site coordinates are one-based and inclusive. For each protein, we sorted the unique validated O-GlcNAc positions. With a maximum gap of *g*, single-linkage segmentation joins consecutive sites whose coordinate difference is at most *g*. We retain a component only if it contains at least three sites. We repeated this operation at gap values of 5, 8, 10, 12 and 15 residues and retained a site only if it belonged to a qualifying component at every value. Because increasing *g* can only merge or extend components, membership at all five nested values is mathematically equivalent to membership at the strictest value, *g* = 5. We referred to the surviving positions as strict core sites. We then re-segmented these core sites at *g* = 10, again requiring at least three sites, and defined each consensus region as the inclusive interval from the first to the last core site in the resulting component. This second pass can merge strict core chains separated by 6 to 10 residues. Regions therefore have variable widths, and single-linkage grouping imposes no maximum length. **Figure S1A** tests the sensitivity of final grouping at gaps of 8, 10 and 12 while holding the 4,196 core sites fixed. The term *consensus region* denotes this fixed two-stage operational object, not a biological boundary or a vote among independent segmentations.

### Region-definition sensitivity

This sensitivity analysis was developed after inspection of the primary results. We evaluated a complete grid of strict-core gaps from 3 to 7 residues, minimum component sizes of 3 to 5 sites and final grouping gaps of 8, 10 and 12 residues. Catalog summaries include region, site and protein counts, site-set Jaccard similarity to the primary definition and the fraction of primary intervals touched by an alternative interval. We then fixed the final grouping gap at 10 and refit protein-grouped models for all 15 strict-core definitions. The composition-only model uses the seven non-serine/threonine composition features. The covariate model uses disorder and serine/threonine density. The adjusted-composition model combines those covariates with composition but excludes spacing and other geometry features. For each definition, five-fold GroupKFold generated held-out scores. Within-protein area under the curve was macro-averaged over proteins containing both label classes. The adjusted compositional increment is the paired per-protein difference between the adjusted-composition and covariate models, with a 10,000-draw protein bootstrap. The grid and endpoints were fixed before examining the sensitivity results.

### Self-clustering

The self-clustering analysis uses validated site sets independently of the consensus region definition. Sequence validation left 12,491 O-GlcNAc sites on 3,532 proteins from 13,475 input rows. Exclusions comprised 470 rows lacking a canonical sequence, 16 out-of-range positions and 498 residue mismatches. The other inputs were 182,760 phospho-serine/threonine sites on 16,297 proteins, 39,490 acetyl-lysine sites on 8,298 proteins and 62,657 ubiquitin-lysine sites on 9,166 proteins. The phosphorylation filter excluded 36,259 phosphotyrosine rows. All inputs map to 20,329 canonical sequences (**Table S1**).

A protein enters the analysis for a given modification if it carries at least 3 validated sites of that modification. The opportunity universe comprises every serine and threonine residue for O-GlcNAc and phosphorylation and every lysine for acetylation and ubiquitination. A sensitivity universe instead restricts eligibility to the union of observed modified residues for the relevant residue class. For a protein with k sites among n eligible residues, we counted unordered site pairs separated by at most r residues, a distance-based point-pattern summary.^113–114^ The per-protein endpoint is the observed close-pair fraction minus the eligible close-pair fraction. We computed radii of 5, 10, 15, 20, 25 and 30 residues, treating 10 as primary. The radius grid changed between an archived earlier run and the released code. The effect is monotone across every grid used, but the grid was not prespecified; we therefore present the scale curve as a sensitivity analysis.

The null was computed analytically. It treated the sites as a uniform size-k sample drawn without replacement from the n eligible residues. Using falling-factorial probabilities, the null moments followed in closed form from the counts of eligible edges, adjacent edge pairs, and remaining edge pairs. The implementation self-tested these moments against brute-force enumeration on small cases. Group fold was the mean observed fraction divided by the mean null fraction across proteins, with every protein weighted equally; it is not an average of per-protein folds. We computed the O-GlcNAc-to-phospho ratio on the 1,022 proteins carrying both marks and recomputed folds and their ratio from the aggregate numerator and denominator within every bootstrap draw. Because 22 matched proteins have zero observed phospho close pairs, per-protein ratios would be undefined; we therefore retained those proteins and used the aggregate ratio without pseudocounts (**Figure 2B**; **Table S2**).

We estimated uncertainty with 20,000 joint whole-protein bootstrap resamples,^115^ and applied a single index vector simultaneously to all vectors and took percentile intervals at 2.5 and 97.5. For paired contrasts, we also used a 20,000-draw two-sided sign-flip permutation and floor empirical p at 1/(N+1); p-values at that floor are reported as p < 5 × 10⁻⁵, never as point estimates. We controled multiplicity with Benjamini–Hochberg^116–117^ within the full summary grid and Holm^118^ across the primary rows. Only the prespecified Holm-corrected primary rows are quoted; the Benjamini–Hochberg-adjusted exploratory grid is reported for completeness.

The reported O-GlcNAc folds refer to different populations. The marginal value is 8.911 across 1,057 qualifying proteins, whereas 9.025 was the matched-set value for the 1,022 proteins carrying both marks. Only 9.025 enters the 4.074 ratio. We treated the marginal folds as descriptive point estimates and reserve inferential intervals for matched contrasts (**Figure 2B; Table S2**). **Figure 5A** instead displays per-protein observed-minus-expected close-pair fractions, summarized by the median, interquartile range and 1.5-interquartile-range whiskers, with outliers retained.

### Adversarial-deletion sensitivity

For the 1,057 qualifying O-GlcNAc proteins at radius 10 in the all-serine/threonine opportunity universe, we ranked proteins by observed minus null close-pair fraction, descending, with accession as a deterministic tie-break. We removed proteins in this order and recomputed the same group-fold estimand, mean observed close-pair fraction divided by mean null close-pair fraction, after every deletion. As a descriptive reference, we generated 500 deterministic hash-ordered removal curves and plotted their 2.5th to 97.5th percentile envelope at each deletion fraction. Deleting the strongest effects first tests sensitivity to their removal, but this order is not a mathematically optimal deletion sequence. The random-removal envelope is a descriptive reference rather than a confidence interval or p value. This analysis was developed after inspection of the primary results and is reported as a non-prespecified sensitivity analysis.

### Protein-population breadth and evidence restrictions

Breadth was estimated directly from the per-protein observed-minus-null close-pair fraction rather than from counts of proteins crossing a significance threshold. At the primary radius, we reported two fractions: qualifying proteins with positive excess and matched proteins for which O-GlcNAc excess exceeds phosphorylation excess. We also reported the fraction satisfying each criterion at every tested radius. Wilson intervals describe these protein-population fractions. This avoids conflating effect direction with the site-count-dependent power of a separate test in every protein.

Two post hoc robustness populations retain only O-GlcNAc sites supported by at least two distinct PubMed records or by at least two distinct, exactly mapped peptide sequences. Each population used the same sequence validation, minimum site count, exact all-serine/threonine opportunity expectation, primary radius and whole-protein bootstrap as the unrestricted analysis. Because the restrictions altered both the proteins and sites represented, their folds were evidence-sensitivity estimates rather than direct effect-size comparators.

The peptide-exposure-conditioned sensitivity maps reported peptides exactly to the canonical protein sequence and assigns a deterministic theoretical tryptic interval only when no reported peptide maps to a site. Within each protein, eligible serines and threonines are partitioned by residue identity and the exact set of observed peptide intervals covering them. Every simulation redraws sites without replacement within these disjoint strata, preserving the protein’s total site count, serine/threonine composition, unique positions and peptide exposure. We use 2,000 draws per protein with deterministic accession-derived seeds. At each radius, the summary population contains only proteins whose conditioned null has nonzero close-pair variance; degenerate proteins remain in the audit output and contribute to the separately retained all-protein fold. This sensitivity was developed after inspection of the primary results.

### Regional tiles, feature sets, and prediction

We constructed 51-residue tiles spanning center −26 to center +24, stepped by 10 across every region-bearing protein. We labeled a tile positive if its center lay within a region ±15 residues, making the labels regional rather than protein-level. We used five-fold cross-validation grouped by accession, so every prediction was protein-held-out, consistent with the principle that dependent observations should remain in the same validation block.^119^ We evaluated four feature sets separately. Composition comprises seven within-tile fractions: acidic (D+E), alanine, aromatic (F+W+Y), proline, Q+N, net charge (K+R−D−E), and hydrophobic (A+V+I+L+M). It contains no serine/threonine term and no spacing term. Geometry comprises four features: serine/threonine density, mean serine/threonine gap, standard deviation of that gap, and the fraction of gaps of 5 residues or fewer. Disorder is the mean IUPred3 score over the tile’s ±25 window, and stfrac denotes the serine/threonine fraction of that window. We used scikit-learn’s histogram gradient-boosting classifier,^120^ with 300 iterations, maximum depth 3, learning rate 0.04, L2 regularization 1, and random state 42. The exact scikit-learn runtime version used for the reported analysis was not recorded. The high-disorder, high-serine/threonine stratum comprises tiles at or above the median of both disorder and serine/threonine fraction. We compute within-protein area under the curve separately for each feature set from held-out predictions, restrict the calculation to proteins containing both positive and negative tiles, and then macro-average the values. The primary address-level value uses composition-only predictions. Uncertainty comes from a 10,000-draw bootstrap over per-protein values.^115^

### Enhanced regional scanner

The enhanced scanner used the same protein cohort, tile centers and regional labels as the legacy scanner. Its 157 sequence-derived features were calculated at radii of 10, 20 and 40 residues and comprise 57 non-serine/threonine composition features, 33 serine/threonine geometry features, one predicted-disorder feature and 66 reduced-alphabet arrangement features. Non-serine/threonine composition is normalized within the non-serine/threonine residues so that the composition family cannot reconstruct acceptor density. The classifier used a histogram gradient-boosting model with at most 600 iterations, maximum depth 4, learning rate 0.03, L2 regularization 1, average-precision early stopping, 10% internal validation, 30 rounds without improvement and random state 42. We evaluated it with five outer GroupKFold partitions by accession. Within each outer-training partition, three-fold GroupKFold predictions selected among the legacy model, the enhanced model and a class-balanced enhanced model by pooled average precision; the outer test fold was never used for model choice. All five outer folds selected the unweighted enhanced model. Operating thresholds were likewise estimated only from inner grouped out-of-fold negative scores. We evaluated negative-score percentiles of 90, 95, 98, 99 and 99.5. At each threshold, a consensus region was counted as recovered when at least one above-threshold tile center fell within its span extended by 15 residues. Figure 6D connects the same calibration settings between models; these are not equal calling budgets. The evaluation contains 314,040 tiles from 3,535 proteins, including 3,196 positive tiles spanning 824 regions (**Table S5**). Runtime versions for this analysis were Python 3.12.13, NumPy 2.4.3, Polars 1.39.0 and scikit-learn 1.8.0.

### Clustered versus isolated acceptors

We measured a composition feature, local disorder, and local serine/threonine fraction over a 51-residue window centered on the acceptor. We then used site-level ordinary least squares with the composition feature as the outcome and a cluster indicator, local disorder, and local serine/threonine fraction as predictors. Inference uses cluster-robust covariance with protein as the clustering unit,^121^ so the coefficient is site-level but the inferential unit is the protein. Because isolated acceptors are themselves OGT substrates, this comparison held the enzyme’s intrinsic preference constant by construction.

### Proline positional profiles

We tabulated proline occupancy at offsets −5 to +5 around each acceptor and defined the flank as offsets {−4, −3, −2, +2, +3, +4}. We first computed per-protein means. The reported statistic is mean(+1) divided by mean(flank) across proteins, with a 10,000-draw whole-protein bootstrap.

### Phosphosite-to-region distance

We matched each phosphosite to a same-protein control serine or threonine that is not a phosphosite. Controls were selected greedily and without replacement by nearest neighbor on standardized local disorder (mean IUPred3 over ±25) and local serine/threonine fraction. We computed the distance to the nearest region boundary for both members of each pair and scored positions inside a region as 0. We evaluated the empirical cumulative difference continuously from 0 to 60 residues and bootstrapped per-protein differences for 5,000 draws per radius. The 80% power minimum detectable effect is reported alongside the estimate.

### Same-site co-occurrence against opportunity nulls

In the protein-level arm, we hold the phospho count fixed per protein and never move O-GlcNAc positions. Expected co-occurrence is the exact hypergeometric mean under three nested nulls: N0 redistributes phosphosites over all residues, N1 over the serine/threonine pool, and N2 within global disorder-quintile strata of the serine/threonine pool. This stratification preserves the observed per-protein phospho disorder profile exactly. We take quintile cutpoints from the pooled serine/threonine disorder distribution across all analyzed proteins. The reported ratio is summed observed over summed expected, with a 10,000-draw whole-protein bootstrap.

The local arm is primary. For each O-GlcNAc site, the control set comprises non-O-GlcNAc serine/threonine positions within the same window, optionally restricted to the same residue identity. Observed is a binary indicator of whether the acceptor is also a phosphosite; expected is the fraction of matched local controls that are phosphosites. We report windows of ±10, ±25 and ±50 residues under the same resampling scheme, with the ±25 residue-matched configuration as primary.

### Kinome scoring

We matched cluster acceptors to same-protein control serine/threonine residues carrying neither O-GlcNAc nor phospho annotation. Controls were selected greedily and without replacement by nearest neighbor on standardized local disorder (±12 mean) and serine/threonine fraction of the 51-residue window. We scored fifteen-mer peptides spanning −7 to +7, padded where necessary, against the full serine/threonine kinase position-weight-matrix atlas,^5^ restricted to matrices flagged serine/threonine. The primary statistic was the count of kinases scoring above the 90th percentile, differenced between the cluster acceptor and matched control and averaged per protein, with a 20,000-draw whole-protein bootstrap. **Figure 5C** displays all 465 paired per-protein differences in high-scoring kinase count. **Figure S4** displays mean percentile shifts for each kinase, with descriptive family means and interquartile ranges. Kinases share the same site pairs and are not independent biological replicates; no family-level significance test is implied.

### Exact-column and local serine/threonine availability

For each region site with an aligned column, exact availability indicated whether the ortholog residue at that column is serine or threonine. Local availability indicates whether any serine or threonine appears at columns aligned to human positions within ±5 residues. The neighborhood was defined in human residue coordinates, not by a fixed number of alignment columns. We reported the observed fractions per species and their paired local-minus-exact differences, with 95% intervals from a 10,000-draw whole-protein bootstrap. Both endpoints measured residue availability rather than experimentally observed modification in the other orthologs.

### Alignment-free cross-species transfer

We constructed tiles from sequence alone and stepped them by 10 residues. We computed composition features at three window sizes (±10, ±20, ±40): serine/threonine fraction, acidic, aromatic, alanine, proline, Q+N, net charge, and a disorder-proxy composition term. The proxy was the fraction of P, E, S, Q, K, R, G, D and N, giving 24 features in total. At prediction time, the model used no further alignment, disorder prediction, or annotation. We trained a scikit-learn histogram gradient-boosting classifier^120^ on human tiles, with 500 iterations, maximum depth 4, learning rate 0.03, L2 regularization 1, and random state 42. We built target-species labels by applying the same consensus segmentation to each species’ independently annotated sites, including the Arabidopsis and rice datasets.^43–44^ We restricted the mouse evaluation to gene-disjoint proteins whose gene symbols did not appear in the human training set, reducing exact gene-level overlap without excluding sequence homology. For the reciprocal test, we train on rice tiles and predict human. Intervals are 2,000-draw protein bootstraps.^115^

### Directional substitution and composition decomposition

We treated acidic and aromatic residues {D, E, F, W, Y} as one class. For each region, we selected a length-, serine/threonine- and disorder-matched same-protein control window (serine/threonine fraction within 0.10, mean disorder within 0.15, non-overlapping with any region). We examined aligned columns in each ortholog, excluding columns within three residues of an alignment gap. A substitution counts when the human and ortholog residues differ and the human residue is not itself in the class; a gain occurs when the ortholog residue is in the class. The rate ratio is region gains over control gains with a Haldane correction. We bootstrap the ratio over proteins with 10,000 draws at three rungs: mammal (mouse, rat), vertebrate (adding zebrafish), and all orthologs. The composition decomposition contrasts a geometry-only model using serine/threonine density alone, a composition-only model using the seven non-serine/threonine features, and a model using both, under five-fold protein-grouped cross-validation. The reported increment was both minus geometry.

### Composition versus position conservation, null-calibrated

For each orthologous region pair with at least 8 aligned columns, we computed the correlation between the human and ortholog amino-acid composition vectors and the correlation between the binary vectors of modified-site positions. These measures have different natural baselines, so we calibrated each against two nulls. The first is an equal-length non-orthologous window from the same ortholog protein, separated from the true span by a 10-residue margin. The second is an equal-length window from a randomly chosen different ortholog protein of the same species. We scored composition three ways (raw-count Pearson correlation, cosine similarity on normalized frequencies, and one minus Jensen–Shannon divergence). For each metric separately, the reported statistic is the excess over null, never the difference between the composition and position metrics. We report positional correlation with zero imputation, so pairs lacking ortholog sites contribute zero; this treatment was used primary because it handles absent annotation consistently across arms.

### Reproducibility

The archived self-clustering resampling used seed 20260814. All other stochastic analyses used base seed 42 and deterministic analysis-specific offsets derived from hashed analysis tokens. Snakemake orchestrates the workflow,^122^ and region-dependent result files recorded the SHA-256 hash of the region object against which they were computed. Self-clustering outputs were identified separately because that analysis operated directly on validated site sets. Scripts treated the repository as immutable input and write only to a separate output tree, following established reproducible-computing practices.^123^ Analysis, workflow and figure-generation code was written with assistance from generative AI coding tools, including Claude (Anthropic). The authors reviewed the code, and the archived workflow regenerated the reported analyses from the frozen inputs and checked them against the archived results.

### Quantification and statistical analysis

The unit of resampling and inference is the whole protein unless stated otherwise. Exact analysis populations, observation counts, estimands, intervals and multiplicity corrections are reported beside each result in T**able S2**. Bootstrap intervals were percentile intervals from whole-protein resampling; the number of draws was specified in the relevant Method Details subsection. Paired tests use the same protein index across compared vectors. Empirical permutation p-values include a plus-one correction and are never reported below the reciprocal of the number of permutations plus one. Benjamini–Hochberg or Holm adjustment is applied only within the explicitly identified analysis family. Classifiers were evaluated with folds grouped by protein accession, and model selection and score-threshold calibration for the enhanced scanner occured only inside each outer-training partition. No statistical method was used to predetermine sample size, and no qualifying protein was excluded after analysis except through the prespecified filters described above.

## Supplemental information

Document S1. Figures S1–S4

Table S1. Data sources, releases, validation and filtering, related to STAR Methods

Table S2. Statistical results and analysis populations, related to Figures 2–6 and STAR Methods

Table S3. Region-definition sensitivity grid, related to Figures S1 and S2

Table S4. Per-protein self-clustering and localization analyses, related to Figures 2 and 3

Table S5. Cross-species transfer and model evaluation, related to Figures 4 and 6

## References

1. Manning, G., Whyte, D.B., Martinez, R., Hunter, T., and Sudarsanam, S. (2002). The protein kinase complement of the human genome. Science 298, 1912–1934. 10.1126/science.1075762

2. Songyang, Z., Blechner, S., Hoagland, N., Hoekstra, M.F., Piwnica-Worms, H., and Cantley, L.C. (1994). Use of an oriented peptide library to determine the optimal substrates of protein kinases. Curr. Biol. 4, 973–982. 10.1016/S0960-9822(00)00221-9

3. Songyang, Z., Lu, K.P., Kwon, Y.T., Tsai, L.-H., Filhol, O., Cochet, C., Brickey, D.A., Soderling, T.R., Bartleson, C., Graves, D.J., et al. (1996). A structural basis for substrate specificities of protein Ser/Thr kinases: primary sequence preference of casein kinases I and II, NIMA, phosphorylase kinase, calmodulin-dependent kinase II, CDK5, and Erk1. Mol. Cell. Biol. 16, 6486–6493. 10.1128/MCB.16.11.6486

4. Miller, M.L., Jensen, L.J., Diella, F., Jørgensen, C., Tinti, M., Li, L., Hsiung, M., Parker, S.A., Bordeaux, J., Sicheritz-Ponten, T., et al. (2008). Linear motif atlas for phosphorylation-dependent signaling. Sci. Signal. 1, ra2. 10.1126/scisignal.1159433

5. Johnson, J.L., Yaron, T.M., Huntsman, E.M., Kerelsky, A., Song, J., Regev, A., Lin, T.-Y., Liberatore, K., Cizin, D.M., Cohen, B.M., et al. (2023). An atlas of substrate specificities for the human serine/threonine kinome. Nature 613, 759– 766. 10.1038/s41586-022-05575-3

6. Torres, C.R., and Hart, G.W. (1984). Topography and polypeptide distribution of terminal N-acetylglucosamine residues on the surfaces of intact lymphocytes: evidence for O-linked GlcNAc. J. Biol. Chem. 259, 3308–3317. 10.1016/S0021-9258(17)43295-9

7. Holt, G.D., and Hart, G.W. (1986). The subcellular distribution of terminal N-acetylglucosamine moieties: localization of a novel protein-saccharide linkage, O-linked GlcNAc. J. Biol. Chem. 261, 8049–8057. 10.1016/S0021-9258(19)57510-X

8. Kreppel, L.K., Blomberg, M.A., and Hart, G.W. (1997). Dynamic glycosylation of nuclear and cytosolic proteins: cloning and characterization of a unique O-GlcNAc transferase with multiple tetratricopeptide repeats. J. Biol. Chem. 272, 9308– 9315. 10.1074/jbc.272.14.9308

9. Lubas, W.A., Frank, D.W., Krause, M., and Hanover, J.A. (1997). O-linked GlcNAc transferase is a conserved nucleocytoplasmic protein containing tetratricopeptide repeats. J. Biol. Chem. 272, 9316–9324. 10.1074/jbc.272.14.9316

10. Janetzko, J., and Walker, S. (2014). The making of a sweet modification: structure and function of O-GlcNAc transferase. J. Biol. Chem. 289, 34424–34432. 10.1074/jbc.R114.604405

11. Levine, Z.G., and Walker, S. (2016). The biochemistry of O-GlcNAc transferase: which functions make it essential in mammalian cells? Annu. Rev. Biochem. 85, 631–657. 10.1146/annurev-biochem-060713-035344

12. Wulff-Fuentes, E., Berendt, R.R., Massman, L., Danner, L., Malard, F., Vora, J., Kahsay, R., and Olivier-Van Stichelen, S. (2021). The human O-GlcNAcome database and meta-analysis. Sci. Data 8, 25. 10.1038/s41597-021-00810-4

13. Hanover, J.A., Krause, M.W., and Love, D.C. (2010). The hexosamine signaling pathway: O-GlcNAc cycling in feast or famine. Biochim. Biophys. Acta 1800, 80–95. 10.1016/j.bbagen.2009.07.017

14. Morales, M.M., and Pratt, M.R. (2024). The post-translational modification O-GlcNAc is a sensor and regulator of metabolism. Open Biol. 14, 240209. 10.1098/rsob.240209

15. Woo, C.M., Lund, P.J., Huang, A.C., Davis, M.M., Bertozzi, C.R., and Pitteri, S.J. (2018). Mapping and quantification of over 2000 O-linked glycopeptides in activated human T cells with isotope-targeted glycoproteomics (IsoTaG). Mol. Cell. Proteomics 17, 764–775. 10.1074/mcp.RA117.000261

16. Liu, T.-W., Myschyshyn, M., Sinclair, D.A., Cecioni, S., Beja, K., Honda, B.M., Morin, R.D., and Vocadlo, D.J. (2017). Genome-wide chemical mapping of O-GlcNAcylated proteins in Drosophila melanogaster. Nat. Chem. Biol. 13, 161–167. 10.1038/nchembio.2247

17. Qin, W., Xie, Z., Wang, J., Ou, G., Wang, C., and Chen, X. (2020). Chemoproteomic profiling of O-GlcNAcylation in Caenorhabditis elegans. Biochemistry 59, 3129–3134. 10.1021/acs.biochem.9b00622

18. Malard, F., Wulff-Fuentes, E., Berendt, R.R., Didier, G., and Olivier-Van Stichelen, S. (2021). Automatization and self-maintenance of the O-GlcNAcome catalog: a smart scientific database. Database 2021, baab039. 10.1093/database/baab039

19. Lazarus, M.B., Nam, Y., Jiang, J., Sliz, P., and Walker, S. (2011). Structure of human O-GlcNAc transferase and its complex with a peptide substrate. Nature 469, 564–567. 10.1038/nature09638

20. Pathak, S., Alonso, J., Schimpl, M., Rafie, K., Blair, D.E., Borodkin, V.S., Schüttelkopf, A.W., Albarbarawi, O., and van Aalten, D.M.F. (2015). The active site of O-GlcNAc transferase imposes constraints on substrate sequence. Nat. Struct. Mol. Biol. 22, 744–750. 10.1038/nsmb.3063

21. Schimpl, M., Zheng, X., Borodkin, V.S., Blair, D.E., Ferenbach, A.T., Schüttelkopf, A.W., Navratilova, I., Aristotelous, T., Albarbarawi, O., Robinson, D.A., et al. (2012). O-GlcNAc transferase invokes nucleotide sugar pyrophosphate participation in catalysis. Nat. Chem. Biol. 8, 969–974. 10.1038/nchembio.1108

22. Jínek, M., Rehwinkel, J., Lazarus, B.D., Izaurralde, E., Hanover, J.A., and Conti, E. (2004). The superhelical TPR-repeat domain of O-linked GlcNAc transferase exhibits structural similarities to importin α. Nat. Struct. Mol. Biol. 11, 1001–1007. 10.1038/nsmb833

23. Chong, P.A., Nosella, M.L., Vanama, M., Ruiz-Arduengo, R., and Forman-Kay, J.D. (2023). Exploration of O-GlcNAc transferase glycosylation sites reveals a target sequence compositional bias. J. Biol. Chem. 299, 104629. 10.1016/j.jbc.2023.104629

24. Bah, A., and Forman-Kay, J.D. (2016). Modulation of intrinsically disordered protein function by post-translational modifications. J. Biol. Chem. 291, 6696–6705. 10.1074/jbc.R115.695056

25. Woodsmith, J., Casado-Medrano, V., Benlasfer, N., Eccles, R.L., Hutten, S., Heine, C.L., Thormann, V., Abou-Ajram, C., Rocks, O., Dormann, D., et al. (2018). Interaction modulation through arrays of clustered methyl-arginine protein modifications. Life Sci. Alliance 1, e201800178. 10.26508/lsa.201800178

26. Moses, D., Ginell, G.M., Holehouse, A.S., and Sukenik, S. (2023). Intrinsically disordered regions are poised to act as sensors of cellular chemistry. Trends Biochem. Sci. 48, 1019–1034. 10.1016/j.tibs.2023.08.001

27. Langstein-Skora, I., Schmid, A., Huth, F., Shabani, D., Spechtenhauser, L., Likhodeeva, M., Kunert, F., Metzner, F.J., Emenecker, R.J., Richardson, M.O., et al. (2026). Sequence and chemical specificity define the functional landscape of intrinsically disordered regions. Nat. Cell Biol. 28, 323–337. 10.1038/s41556-025-01867-8

28. Ruff, K.M., King, M.R., Ying, A.W., Liu, V., Pant, A., Lieberman, W.E., Shinn, M.K., Su, X., Kadoch, C., and Pappu, R.V. (2026). Molecular grammars of predicted intrinsically disordered regions that span the human proteome. Cell 189, 323–342.e17. 10.1016/j.cell.2025.10.019

29. Holehouse, A.S., and Kragelund, B.B. (2024). The molecular basis for cellular function of intrinsically disordered protein regions. Nat. Rev. Mol. Cell Biol. 25, 187–211. 10.1038/s41580-023-00673-0

30. Zarin, T., Tsai, C.N., Nguyen Ba, A.N., and Moses, A.M. (2017). Selection maintains signaling function of a highly diverged intrinsically disordered region. Proc. Natl Acad. Sci. USA 114, E1450–E1459. 10.1073/pnas.1614787114

31. Zarin, T., Strome, B., Nguyen Ba, A.N., Alberti, S., Forman-Kay, J.D., and Moses, A.M. (2019). Proteome-wide signatures of function in highly diverged intrinsically disordered regions. eLife 8, e46883. 10.7554/eLife.46883

32. Ma, J., Li, Y., Hou, C., and Wu, C. (2021). O-GlcNAcAtlas: a database of experimentally identified O-GlcNAc sites and proteins. Glycobiology 31, 719–723. 10.1093/glycob/cwab003

33. Chalkley, R.J., Thalhammer, A., Schoepfer, R., and Burlingame, A.L. (2009). Identification of protein O-GlcNAcylation sites using electron transfer dissociation mass spectrometry on native peptides. Proc. Natl Acad. Sci. USA 106, 8894–8899. 10.1073/pnas.0900288106

34. Hahne, H., Moghaddas Gholami, A., and Küster, B. (2012). Discovery of O-GlcNAc-modified proteins in published large-scale proteome data. Mol. Cell. Proteomics 11, 843–850. 10.1074/mcp.M112.019463

35. Trinidad, J.C., Barkan, D.T., Gulledge, B.F., Thalhammer, A., Sali, A., Schoepfer, R., and Burlingame, A.L. (2012). Global identification and characterization of both O-GlcNAcylation and phosphorylation at the murine synapse. Mol. Cell. Proteomics 11, 215–229. 10.1074/mcp.O112.018366

36. Brockhausen, I., Wandall, H.H., Ten Hagen, K.G., and Stanley, P. (2022). O-GalNAc glycans. In Essentials of Glycobiology, Fourth Edition, A. Varki, R.D. Cummings, J.D. Esko, et al., eds. (Cold Spring Harbor Laboratory Press), Chapter 10. https://www.ncbi.nlm.nih.gov/books/NBK579921/

37. Bansil, R., and Turner, B.S. (2006). Mucin structure, aggregation, physiological functions and biomedical applications. Curr. Opin. Colloid Interface Sci. 11, 164–170. 10.1016/j.cocis.2005.11.001

38. Lang, T. (2022). Tandem repeats structure of gel-forming mucin domains could be revealed by SMRT sequencing data. Sci. Rep. 12, 20652. 10.1038/s41598-022-25262-7

39. Shogren, R., Gerken, T.A., and Jentoft, N. (1989). Role of glycosylation on the conformation and chain dimensions of O-linked glycoproteins: light-scattering studies of ovine submaxillary mucin. Biochemistry 28, 5525–5536. 10.1021/bi00439a029

40. Kearns, F.L., Rosenfeld, M.A., Dommer, A.C., Casalino, L., and Amaro, R.E. (2024). Breaking down the bottlebrush: atomically detailed structural dynamics of mucins. J. Chem. Inf. Model. 64, 7949–7965. 10.1021/acs.jcim.4c00613

41. Lotthammer, J.M., Ginell, G.M., Griffith, D., Emenecker, R.J., and Holehouse, A.S. (2024). Direct prediction of intrinsically disordered protein conformational properties from sequence. Nat. Methods 21, 465–476. 10.1038/s41592-023-02159-5

42. Ryan, P., Xu, m., Davey, A.K., Danon, J.J., Mellick, G.D., Kassiou, M., Rudrawar, S. (2019). O-GlcNAc modification protetcts against protein mismolding and aggregation in neurodegenerative disease. ACS Chem. Neurosci. 10, 2209– 2221. 10.1021/acschemneuro.9b00143

43. Xu, S.-L., Chalkley, R.J., Maynard, J.C., Wang, W., Ni, W., Jiang, X., Shin, K., Cheng, L., Savage, D., Hühmer, A.F.R., et al. (2017). Proteomic analysis reveals O-GlcNAc modification on proteins with key regulatory functions in Arabidopsis. Proc. Natl Acad. Sci. USA 114, E1536–E1543. 10.1073/pnas.1610452114

44. Li, X., Lei, C., Song, Q., Bai, L., Cheng, B., Qin, K., Li, X., Ma, B., Wang, B., Zhou, W., et al. (2023). Chemoproteomic profiling of O-GlcNAcylated proteins and identification of O-GlcNAc transferases in rice. Plant Biotechnol. J. 21, 742– 753. 10.1111/pbi.13991

45. Hartweck, L.M., Genger, R.K., Grey, W.M., and Olszewski, N.E. (2006). SECRET AGENT and SPINDLY have overlapping roles in the development of Arabidopsis thaliana L. Heyn. J. Exp. Bot. 57, 865–875. 10.1093/jxb/erj071

46. Hartweck, L.M., Scott, C.L., and Olszewski, N.E. (2002). Two O-linked N-acetylglucosamine transferase genes of Arabidopsis thaliana L. Heynh. have overlapping functions necessary for gamete and seed development. Genetics 161, 1279–1291. 10.1093/genetics/161.3.1279

47. Xing, L., Liu, Y., Xu, S., Xiao, J., Wang, B., Deng, H., Lu, Z., Xu, Y., and Chong, K. (2018). Arabidopsis O-GlcNAc transferase SEC activates histone methyltransferase ATX1 to regulate flowering. EMBO J. 37, e98115. 10.15252/embj.201798115

48. Sinclair, D.A.R., Syrzycka, M., Macauley, M.S., Rastgardani, T., Komljenovic, I., Vocadlo, D.J., Brock, H.W., and Honda, B.M. (2009). Drosophila O-GlcNAc transferase (OGT) is encoded by the Polycomb group (PcG) gene, super sex combs (sxc). Proc. Natl Acad. Sci. USA 106, 13427–13432. 10.1073/pnas.0904638106

49. Hedges, S.B., Blair, J.E., Venturi, M.L., and Shoe, J.L. (2004). A molecular timescale of eukaryote evolution and the rise of complex multicellular life. BMC Evol. Biol. 4, 2. 10.1186/1471-2148-4-2

50. Hart, G.W., Greis, K.D., Dong, L.-Y.D., Blomberg, M.A., Chou, T.-Y., Jiang, M.-S., Roquemore, E.P., Snow, D.M., Kreppel, L.K., Cole, R.N., et al. (1995). O-linked N-acetylglucosamine: the “yin–yang” of Ser/Thr phosphorylation? In Glycoimmunology, A. Alavi and J.S. Axford, eds. Advances in Experimental Medicine and Biology 376 (Springer), pp. 115–123. 10.1007/978-1-4615-1885-3_10

51. Hart, G.W., Slawson, C., Ramirez-Correa, G., and Lagerlof, O. (2011). Cross talk between O-GlcNAcylation and phosphorylation: roles in signaling, transcription, and chronic disease. Annu. Rev. Biochem. 80, 825–858. 10.1146/annurev-biochem-060608-102511

52. Leney, A.C., El Atmioui, D., Wu, W., Ovaa, H., and Heck, A.J.R. (2017). Elucidating crosstalk mechanisms between phosphorylation and O-GlcNAcylation. Proc. Natl Acad. Sci. USA 114, E7255–E7261. 10.1073/pnas.1620529114

53. Comer, F.I., and Hart, G.W. (2000). O-glycosylation of nuclear and cytosolic proteins. J. Biol. Chem. 275, 29179– 29182. 10.1074/jbc.R000010200

54. van der Laarse, S.A.M., Leney, A.C., and Heck, A.J.R. (2018). Crosstalk between phosphorylation and O-GlcNAcylation: friend or foe. FEBS J. 285, 3152–3167. 10.1111/febs.14491

55. Wang, Z., Guçek, M., and Hart, G.W. (2008). Cross-talk between GlcNAcylation and phosphorylation: site-specific phosphorylation dynamics in response to globally elevated O-GlcNAc. Proc. Natl Acad. Sci. USA 105, 13793–13798. 10.1073/pnas.0806216105

56. Zachara, N.E. (2018). Critical observations that shaped our understanding of the function(s) of intracellular glycosylation (O-GlcNAc). FEBS Lett. 592, 3950–3975. 10.1002/1873-3468.13286

57. Rexach, J.E., Rogers, C.J., Yu, S.-H., Tao, J., Sun, Y.E., and Hsieh-Wilson, L.C. (2010). Quantification of O-glycosylation stoichiometry and dynamics using resolvable mass tags. Nat. Chem. Biol. 6, 645–651. 10.1038/nchembio.412

58. Wu, J.-L., Wu, H.-Y., Tsai, D.-Y., Chiang, M.-F., Chen, Y.-J., Gao, S., Lin, C.-C., Lin, C.-H., Khoo, K.-H., Chen, Y.-J., et al. (2016). Temporal regulation of Lsp1 O-GlcNAcylation and phosphorylation during apoptosis of activated B cells. Nat. Commun. 7, 12526. 10.1038/ncomms12526

59. Griffin, M.E., Thompson, J.W., Xiao, Y., Sweredoski, M.J., Jensen, E.H., Aksenfeld, R.B., Awad, H., Kim, T.D., Schacht, A.L., Choudhry, P., et al. (2026). Functional analysis of O-GlcNAcylation by networking of OGT interactors and substrates. Nat. Chem. Biol. 22, 1262–1273. 10.1038/s41589-025-02108-7

60. Hardivillé, S., Hoedt, E., Mariller, C., Benaïssa, M., and Pierce, A. (2010). O-GlcNAcylation/phosphorylation cycling at Ser10 controls both transcriptional activity and stability of Δ-lactoferrin. J. Biol. Chem. 285, 19205–19218. 10.1074/jbc.M109.080572

61. Smet-Nocca, C., Broncel, M., Wieruszeski, J.-M., Tokarski, C., Hanoulle, X., Leroy, A., Landrieu, I., Rolando, C., Lippens, G., and Hackenberger, C.P.R. (2011). Identification of O-GlcNAc sites within peptides of the Tau protein and their impact on phosphorylation. Mol. BioSyst. 7, 1420–1429. 10.1039/C0MB00337A

62. Bourré, G., Cantrelle, F.-X., Kamah, A., Chambraud, B., Landrieu, I., and Smet-Nocca, C. (2018). Direct crosstalk between O-GlcNAcylation and phosphorylation of Tau protein investigated by NMR spectroscopy. Front. Endocrinol. 9, 595. 10.3389/fendo.2018.00595

63. Rexach, J.E., Clark, P.M., Mason, D.E., Neve, R.L., Peters, E.C., and Hsieh-Wilson, L.C. (2012). Dynamic O-GlcNAc modification regulates CREB-mediated gene expression and memory formation. Nat. Chem. Biol. 8, 253–261. 10.1038/nchembio.770

64. El Hajjar, L., Page, A., Bridot, C., Cantrelle, F.-X., Landrieu, I., and Smet-Nocca, C. (2024). Regulation of glycogen synthase kinase-3β by phosphorylation and O-β-linked N-acetylglucosaminylation: implications on Tau protein phosphorylation. Biochemistry 63, 1513–1533. 10.1021/acs.biochem.4c00095

65. Hanover, J.A., Cohen, C.K., Willingham, M.C., and Park, M.K. (1987). O-linked N-acetylglucosamine is attached to proteins of the nuclear pore: evidence for cytoplasmic and nucleoplasmic glycoproteins. J. Biol. Chem. 262, 9887–9894. 10.1016/S0021-9258(18)48017-9

66. Holt, G.D., Snow, C.M., Senior, A., Haltiwanger, R.S., Gerace, L., and Hart, G.W. (1987). Nuclear pore complex glycoproteins contain cytoplasmically disposed O-linked N-acetylglucosamine. J. Cell Biol. 104, 1157–1164. 10.1083/jcb.104.5.1157

67. Li, B., and Kohler, J.J. (2014). Glycosylation of the nuclear pore. Traffic 15, 347–361. 10.1111/tra.12150

68. Ruba, A., and Yang, W. (2016). O-GlcNAc-ylation in the nuclear pore complex. Cell. Mol. Bioeng. 9, 227–233. 10.1007/s12195-016-0440-0

69. Labokha, A.A., Gradmann, S., Frey, S., Hülsmann, B.B., Urlaub, H., Baldus, M., and Görlich, D. (2013). Systematic analysis of barrier-forming FG hydrogels from Xenopus nuclear pore complexes. EMBO J. 32, 204–218. 10.1038/emboj.2012.302

70. Zhu, Y., Liu, T.-W., Madden, Z., Yuzwa, S.A., Murray, K., Cecioni, S., Zachara, N., and Vocadlo, D.J. (2016). Post-translational O-GlcNAcylation is essential for nuclear pore integrity and maintenance of the pore selectivity filter. J. Mol. Cell Biol. 8, 2–16. 10.1093/jmcb/mjv033

71. Yoo, T.Y., and Mitchison, T.J. (2021). O-GlcNAc modification of nuclear pore complexes accelerates bidirectional transport. J. Cell Biol. 220, e202010141. 10.1083/jcb.202010141

72. Junod, S.L., Rush, C., Tingey, M., and Yang, W. (2025). O-GlcNAc modulation of nuclear pore complexes orchestrates mRNA export efficiency. Proc. Natl Acad. Sci. USA 122, e2502687122. 10.1073/pnas.2502687122

73. Saito, T., and Rehmsmeier, M. (2015). The precision–recall plot is more informative than the ROC plot when evaluating binary classifiers on imbalanced datasets. PLoS ONE 10, e0118432. 10.1371/journal.pone.0118432

74. Davis, J., and Goadrich, M. (2006). The relationship between Precision-Recall and ROC curves. In Proc. 23rd International Conference on Machine Learning, 233–240. 10.1145/1143844.1143874

75. Beausoleil, S.A., Villén, J., Gerber, S.A., Rush, J., and Gygi, S.P. (2006). A probability-based approach for high-throughput protein phosphorylation analysis and site localization. Nat. Biotechnol. 24, 1285–1292. 10.1038/nbt1240

76. Mann, M., and Jensen, O.N. (2003). Proteomic analysis of post-translational modifications. Nat. Biotechnol. 21, 255–261. 10.1038/nbt0303-255

77. Elkan, C., and Noto, K. (2008). Learning classifiers from only positive and unlabeled data. In Proc. 14th ACM SIGKDD International Conference on Knowledge Discovery and Data Mining, 213–220. 10.1145/1401890.1401920

78. Bekker, J., and Davis, J. (2020). Learning from positive and unlabeled data: a survey. Mach. Learn. 109, 719–760. 10.1007/s10994-020-05877-5

79. Lubas, W.A., and Hanover, J.A. (2000). Functional expression of O-linked GlcNAc transferase: domain structure and substrate specificity. J. Biol. Chem. 275, 10983–10988. 10.1074/jbc.275.15.10983

80. Levine, Z.G., Fan, C., Melicher, M.S., Orman, M., Benjamin, T., and Walker, S. (2018). O-GlcNAc transferase recognizes protein substrates using an asparagine ladder in the tetratricopeptide repeat superhelix. J. Am. Chem. Soc. 140, 3510–3513. 10.1021/jacs.7b13546

81. Joiner, C.M., Levine, Z.G., Aonbangkhen, C., Woo, C.M., and Walker, S. (2019). Aspartate residues far from the active site drive O-GlcNAc transferase substrate selection. J. Am. Chem. Soc. 141, 12974–12978. 10.1021/jacs.9b06061

82. Joiner, C.M., Hammel, F.A., Janetzko, J., and Walker, S. (2021). Protein substrates engage the lumen of O-GlcNAc transferase’s tetratricopeptide repeat domain in different ways. Biochemistry 60, 847–853. 10.1021/acs.biochem.0c00981

83. Whitmarsh, A.J., Cavanagh, J., Tournier, C., Yasuda, J., and Davis, R.J. (1998). A mammalian scaffold complex that selectively mediates MAP kinase activation. Science 281, 1671–1674. 10.1126/science.281.5383.1671

84. Kõivomägi, M., Valk, E., Venta, R., Iofik, A., Lepiku, M., Balog, E.R.M., Rubin, S.M., Morgan, D.O., and Loog, M. (2011). Cascades of multisite phosphorylation control Sic1 destruction at the onset of S phase. Nature 480, 128–131. 10.1038/nature10560

85. Carroll, C.W., and Morgan, D.O. (2002). The Doc1 subunit is a processivity factor for the anaphase-promoting complex. Nat. Cell Biol. 4, 880–887. 10.1038/ncb871

86. Rapé, M., Reddy, S.K., and Kirschner, M.W. (2006). The processivity of multiubiquitination by the APC determines the order of substrate degradation. Cell 124, 89–103. 10.1016/j.cell.2005.10.032

87. Meggio, F., and Pinna, L.A. (2003). One-thousand-and-one substrates of protein kinase CK2? FASEB J. 17, 349–368. 10.1096/fj.02-0473rev

88. Shabb, J.B. (2001). Physiological substrates of cAMP-dependent protein kinase. Chem. Rev. 101, 2381–2411. 10.1021/cr000236l

89. Bollen, M., Peti, W., Ragusa, M.J., and Beullens, M. (2010). The extended PP1 toolkit: designed to create specificity. Trends Biochem. Sci. 35, 450–458. 10.1016/j.tibs.2010.03.002

90. Singleton, M.D., and Eisen, M.B. (2024). Evolutionary analyses of intrinsically disordered regions reveal widespread signals of conservation. PLoS Comput. Biol. 20, e1012028. 10.1371/journal.pcbi.1012028

91. Gnad, F., Forner, F., Zielinska, D.F., Birney, E., Gunawardena, J., and Mann, M. (2010). Evolutionary constraints of phosphorylation in eukaryotes, prokaryotes, and mitochondria. Mol. Cell. Proteomics 9, 2642–2653. 10.1074/mcp.M110.001594

92. Freschi, L., Osseni, M., and Landry, C.R. (2014). Functional divergence and evolutionary turnover in mammalian phosphoproteomes. PLoS Genet. 10, e1004062. 10.1371/journal.pgen.1004062

93. Beltrao, P., Albanèse, V., Kenner, L.R., Swaney, D.L., Burlingame, A., Villén, J., Lim, W.A., Fraser, J.S., Frydman, J., and Krogan, N.J. (2012). Systematic functional prioritization of protein posttranslational modifications. Cell 150, 413–425. 10.1016/j.cell.2012.05.036

94. Yuzwa, S.A., Shan, X., Macauley, M.S., Clark, T., Skorobogatko, Y., Vosseller, K., and Vocadlo, D.J. (2012). Increasing O-GlcNAc slows neurodegeneration and stabilizes tau against aggregation. Nat. Chem. Biol. 8, 393–399. 10.1038/nchembio.797

95. Yuzwa, S.A., Cheung, A.H., Okon, M., McIntosh, L.P., and Vocadlo, D.J. (2014). O-GlcNAc modification of tau directly inhibits its aggregation without perturbing the conformational properties of tau monomers. J. Mol. Biol. 426, 1736– 1752. 10.1016/j.jmb.2014.01.004

96. Marotta, N.P., Lin, Y.H., Lewis, Y.E., Ambroso, M.R., Zaro, B.W., Roth, M.T., Arnold, D.B., Langen, R., and Pratt, M.R. (2015). O-GlcNAc modification blocks the aggregation and toxicity of the protein α-synuclein associated with Parkinson’s disease. Nat. Chem. 7, 913–920. 10.1038/nchem.2361

97. Hornbeck, P.V., Kornhauser, J.M., Latham, V., Murray, B., Nandhikonda, V., Nord, A., Skrzypek, E., Wheeler, T., Zhang, B., and Gnad, F. (2019). 15 years of PhosphoSitePlus: integrating post-translationally modified sites, disease variants and isoforms. Nucleic Acids Res. 47, D433–D441. 10.1093/nar/gky1159

98. Huang, K.-Y., Lee, T.-Y., Kao, H.-J., Ma, C.-T., Lee, C.-C., Lin, T.-H., Chang, W.-C., and Huang, H.-D. (2019). dbPTM in 2019: exploring disease association and cross-talk of post-translational modifications. Nucleic Acids Res. 47, D298–D308. 10.1093/nar/gky1074

99. Wilkinson, M.D., Dumontier, M., Aalbersberg, I.J., Appleton, G., Axton, M., Baak, A., Blomberg, N., Boiten, J.-W., da Silva Santos, L.B., Bourne, P.E., et al. (2016). The FAIR Guiding Principles for scientific data management and stewardship. Sci. Data 3, 160018. 10.1038/sdata.2016.18

100. Lu, P., Liu, Y., He, M., Cao, T., Yang, M., Qi, S., Yu, H., and Gao, H. (2023). Cryo-EM structure of human O-GlcNAcylation enzyme pair OGT–OGA complex. Nat. Commun. 14, 6952. 10.1038/s41467-023-42427-8

101. Meek, R.W., Blaza, J.N., Busmann, J.A., Alteen, M.G., Vocadlo, D.J., and Davies, G.J. (2021). Cryo-EM structure provides insights into the dimer arrangement of the O-linked β-N-acetylglucosamine transferase OGT. Nat. Commun. 12, 6508. 10.1038/s41467-021-26796-6

102. Varki, A., Cummings, R.D., Aebi, M., Packer, N.H., Seeberger, P.H., Esko, J.D., Stanley, P., Hart, G., Darvill, A., Kinoshita, T., et al. (2015). Symbol Nomenclature for Graphical Representations of Glycans. Glycobiology 25, 1323– 1324. 10.1093/glycob/cwv091

103. Neelamegham, S., Aoki-Kinoshita, K., Bolton, E., Frank, M., Lisacek, F., Lütteke, T., O’Boyle, N., Packer, N.H., Stanley, P., Toukach, P., et al. (2019). Updates to the Symbol Nomenclature for Glycans guidelines. Glycobiology 29, 620–624. 10.1093/glycob/cwz045

104. UniProt Consortium (2017). UniProt: the universal protein knowledgebase. Nucleic Acids Res. 45, D158–D169. 10.1093/nar/gkw1099

105. Jumper, J., Evans, R., Pritzel, A., Green, T., Figurnov, M., Ronneberger, O., Tunyasuvunakool, K., Bates, R., Žídek, A., Potapenko, A., et al. (2021). Highly accurate protein structure prediction with AlphaFold. Nature 596, 583–589. 10.1038/s41586-021-03819-2

106. Varadi, M., Bertoni, D., Magana, P., Paramval, U., Pidruchna, I., Radhakrishnan, M., Tsenkov, M., Nair, S., Mirdita, M., Yeo, J., et al. (2024). AlphaFold Protein Structure Database in 2024: providing structure coverage for over 214 million protein sequences. Nucleic Acids Res. 52, D368–D375. 10.1093/nar/gkad1011

107. Li, B., Li, H., Lu, L., and Jiang, J. (2017). Structures of human O-GlcNAcase and its complexes reveal a new substrate recognition mode. Nat. Struct. Mol. Biol. 24, 362–369. 10.1038/nsmb.3390

108. Hornbeck, P.V., Zhang, B., Murray, B., Kornhauser, J.M., Latham, V., and Skrzypek, E. (2015). PhosphoSitePlus, 2014: mutations, PTMs and recalibrations. Nucleic Acids Res. 43, D512–D520. 10.1093/nar/gku1267

109. Li, Z., Li, S., Luo, M., Jhong, J.-H., Li, W., Yao, L., Pang, Y., Wang, Z., Wang, R., Ma, R., et al. (2022). dbPTM in 2022: an updated database for exploring regulatory networks and functional associations of protein post-translational modifications. Nucleic Acids Res. 50, D471–D479. 10.1093/nar/gkab1017

110. Erdős, G., Pajkos, M., and Dosztányi, Z. (2021). IUPred3: prediction of protein disorder enhanced with unambiguous experimental annotation and visualization of evolutionary conservation. Nucleic Acids Res. 49, W297–W303. 10.1093/nar/gkab408

111. Altenhoff, A.M., Warwick Vesztrocy, A., Bernard, C., Train, C.-M., Nicheperovich, A., Prieto Baños, S., Julca, I., Moi, D., Nevers, Y., Majidian, S., et al. (2024). OMA orthology in 2024: improved prokaryote coverage, ancestral and extant GO enrichment, a revamped synteny viewer and more in the OMA Ecosystem. Nucleic Acids Res. 52, D513–D521. 10.1093/nar/gkad1020

112. Katoh, K., and Standley, D.M. (2013). MAFFT multiple sequence alignment software version 7: improvements in performance and usability. Mol. Biol. Evol. 30, 772–780. 10.1093/molbev/mst010

113. Ripley, B.D. (1976). The second-order analysis of stationary point processes. J. Appl. Probab. 13, 255–266. 10.2307/3212829

114. Diggle, P.J., Besag, J., and Gleaves, J.T. (1976). Statistical analysis of spatial point patterns by means of distance methods. Biometrics 32, 659–667. 10.2307/2529754

115. Efron, B. (1979). Bootstrap methods: another look at the jackknife. Ann. Stat. 7, 1–26. 10.1214/aos/1176344552

116. Benjamini, Y., and Hochberg, Y. (1995). Controlling the false discovery rate: a practical and powerful approach to multiple testing. J. R. Stat. Soc. B 57, 289–300. 10.1111/j.2517-6161.1995.tb02031.x

117. Benjamini, Y., and Yekutieli, D. (2001). The control of the false discovery rate in multiple testing under dependency. Ann. Stat. 29, 1165–1188. 10.1214/aos/1013699998

118. Holm, S. (1979). A simple sequentially rejective multiple test procedure. Scand. J. Stat. 6, 65–70. https://www.jstor.org/stable/4615733

119. Roberts, D.R., Bahn, V., Ciuti, S., Boyce, M.S., Elith, J., Guillera-Arroita, G., Hauenstein, S., Lahoz-Monfort, J.J., Schröder, B., Thuiller, W., et al. (2017). Cross-validation strategies for data with temporal, spatial, hierarchical, or phylogenetic structure. Ecography 40, 913–929. 10.1111/ecog.02881

120. Pedregosa, F., Varoquaux, G., Gramfort, A., Michel, V., Thirion, B., Grisel, O., Blondel, M., Prettenhofer, P., Weiss, R., Dubourg, V., et al. (2011). Scikit-learn: machine learning in Python. J. Mach. Learn. Res. 12, 2825–2830. https://jmlr.org/papers/v12/pedregosa11a.html

121. Liang, K.-Y., and Zeger, S.L. (1986). Longitudinal data analysis using generalized linear models. Biometrika 73, 13–22. 10.1093/biomet/73.1.13

122. Köster, J., and Rahmann, S. (2012). Snakemake—a scalable bioinformatics workflow engine. Bioinformatics 28, 2520–2522. 10.1093/bioinformatics/bts480

123. Wilson, G., Aruliah, D.A., Brown, C.T., Chue Hong, N.P., Davis, M., Guy, R.T., Haddock, S.H.D., Huff, K.D., Mitchell, I.M., Plumbley, M.D., et al. (2014). Best practices for scientific computing. PLoS Biol. 12, e1001745. 10.1371/journal.pbio.1001745

