## Supplementary material for "Sweet spots, not hotspots: how regional amino-acid composition predicts clustered sugar modification across the soluble proteome": Key Resources Table

Sweet spots: regional sequence composition predicts where a promiscuous glycosyltransferase acts

| REAGENT or RESOURCE | SOURCE | IDENTIFIER |
| --- | --- | --- |
| **Deposited data** | | |
| UniProt human reference proteome | UniProt Consortium (reference 104) | Proteome: UP000005640; https://www.uniprot.org/proteomes/UP000005640 |
| Curated human O-GlcNAcome atlas | Ma et al. (reference 32) | O-GlcNAcAtlas; https://doi.org/10.1093/glycob/cwab003 |
| Phosphoserine and phosphothreonine sites | PhosphoSitePlus (references 97 and 108) | PSP_v6-7-4, release of 16 February 2024; distributed under CC BY-NC-SA 3.0 before PhosphoSitePlus moved to a formal license agreement; https://www.phosphosite.org |
| Lysine acetylation and ubiquitination sites | dbPTM (references 98 and 109) | Release not retained; https://biomics.lab.nycu.edu.tw/dbPTM/ |
| Ortholog assignments | OMA Browser (reference 111) | OMA 2024; https://omabrowser.org |
| Consensus O-GlcNAc region object | This paper | inputs-v1 open-input release; SHA-256: fe455248ac4b41db6a508e467d3081c131755e0e0ad358fb4dc630b3adf21438 |
| Machine-readable analysis results and result ledger | This paper | results/analysis and results/tables; https://doi.org/10.5281/zenodo.24383601 |
| Human O-GlcNAc Database (O-GlcNAcome catalog) | Wulff-Fuentes et al. and Malard et al. (references 12 and 18) | OVSlab export accessed 4 June 2026; https://www.oglcnac.mcw.edu |
| UniProt subcellular location annotations (reviewed human entries) | UniProt Consortium (reference 104) | Retrieved 17 November 2026; https://rest.uniprot.org |
| Full-length human OGT dimer, cryo-EM | Lu et al. (reference 100) | PDB: 7YEA |
| Full-length human OGT dimer, cryo-EM | Meek et al. (reference 101) | PDB: 7NTF |
| Human OGT with UDP and CKII peptide | Lazarus et al. (reference 19) | PDB: 3PE4 |
| Human OGA with glycopeptide (GlcNAc-Ser coordinates) | Li et al. (reference 107) | PDB: 5UN8 |
| FOXK1 AlphaFold model | Jumper et al. and Varadi et al. (references 105 and 106) | AlphaFold DB: AF-P85037-F1, model v6 |

| REAGENT or RESOURCE | SOURCE | IDENTIFIER |
| --- | --- | --- |
| **Software and algorithms** | | |
| IUPred3 | Erdős et al. (reference 110) | https://iupred3.elte.hu; version not retained |
| MAFFT | Katoh and Standley (reference 112) | https://mafft.cbrc.jp/alignment/software/; version not retained |
| Python | Python Software Foundation | Version 3.12.13 for enhanced scanner; https://www.python.org |
| NumPy | NumPy developers | Version 2.4.3 for enhanced scanner; https://numpy.org |
| Polars | Polars developers | Version 1.39.0 for enhanced scanner; https://pola.rs |
| scikit-learn | Pedregosa et al. (reference 120) | Version 1.8.0 for enhanced scanner; https://scikit-learn.org |
| Snakemake | Köster and Rahmann (reference 122) | Version 9.17.1; https://snakemake.github.io |
| DuckDB | DuckDB Foundation | Version 1.5.2; https://duckdb.org |
| PyMOL | Schrödinger, LLC | Version 3.1.0; https://pymol.org |
| RDKit | RDKit developers | Version 2026.09.1; https://www.rdkit.org |
| Regional-code analysis repository | This paper | https://github.com/filiprumenovski/sweet-spots/tree/v1.1.2; version 1.1.2; https://doi.org/10.5281/zenodo.24383601; commit cf9eb75eabb184df15b4e94afd8e682f1c4967f4 |
| **Other** | | |
| Serine/threonine kinase specificity atlas | Johnson et al. (reference 5) | https://doi.org/10.1038/s41586-022-05575-3 |
| Arabidopsis O-GlcNAc proteomics | Xu et al. (reference 43) | https://doi.org/10.1073/pnas.1610452114 |
| Rice O-GlcNAc proteomics | Li et al. (reference 44) | https://doi.org/10.1111/pbi.13991 |
