## Supporting Information and Supplemental Figures for "Sweet spots, not hotspots: how regional amino-acid composition predicts clustered sugar modification across the soluble proteome"

### Sweet spots: regional sequence composition predicts where a promiscuous glycosyltransferase acts


*Document S1. Figures S1–S4*

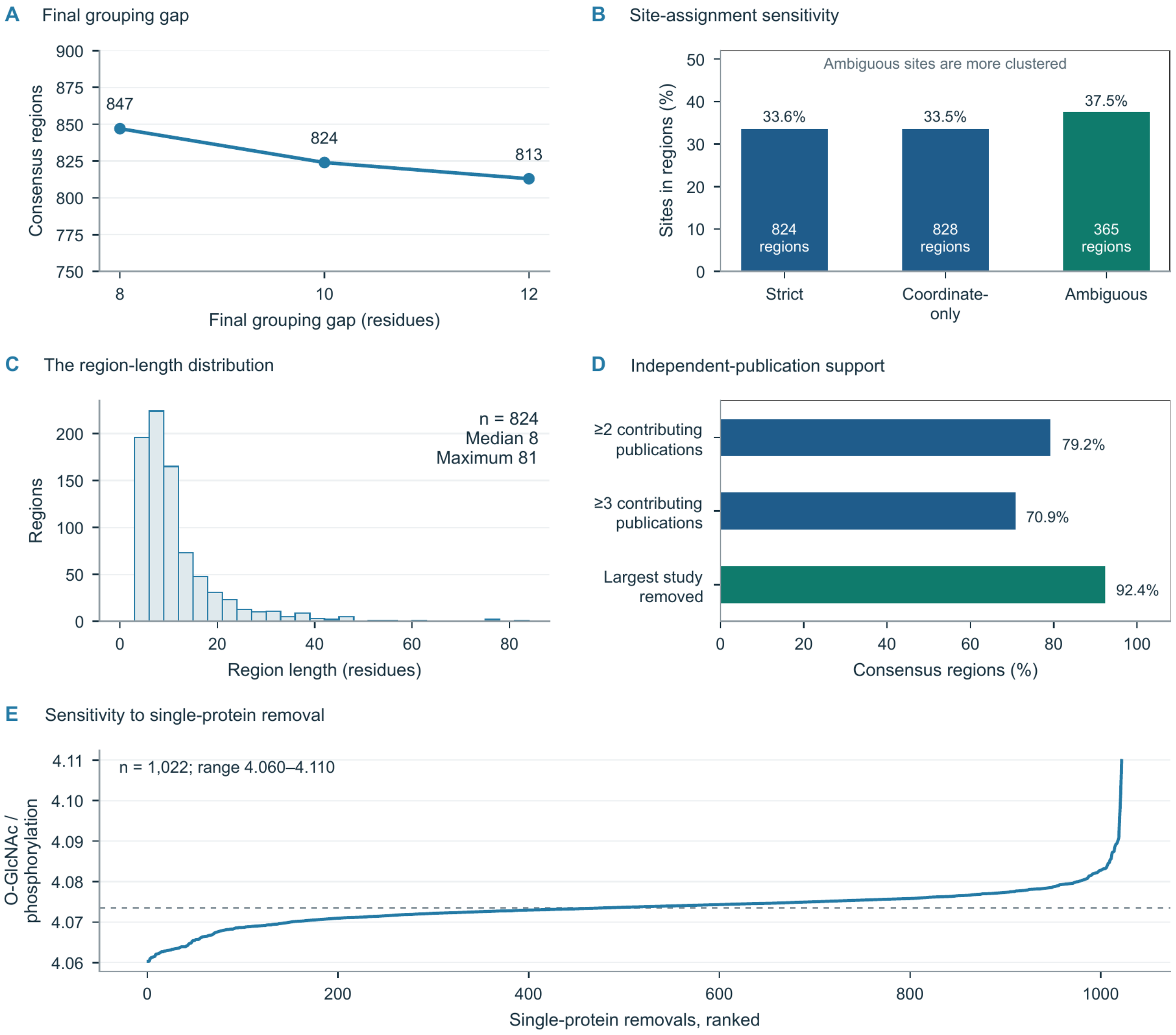


**Figure S1. Region definition and evidence robustness, related to Figure 2.** (A) Sensitivity of final region grouping to gaps of 8, 10 and 12 residues. The strict set of 4,196 core sites is fixed, so this panel tests only how those sites are grouped and where operational boundaries fall. (B) Fraction of sites assigned to regions under strict, coordinate-only and ambiguous-localization definitions; counts below bars give the corresponding number of regions. (C) Distribution of consensus-region lengths. Single-linkage calling imposes no maximum length. (D) Fraction of consensus regions supported by at least two or three publications and retained after removal of the largest contributing study. (E) Leave-one-protein-out sensitivity of the matched O-GlcNAc-to-phosphorylation clustering ratio. Every protein is removed once; the range is 4.060–4.110 around the headline value of 4.074.

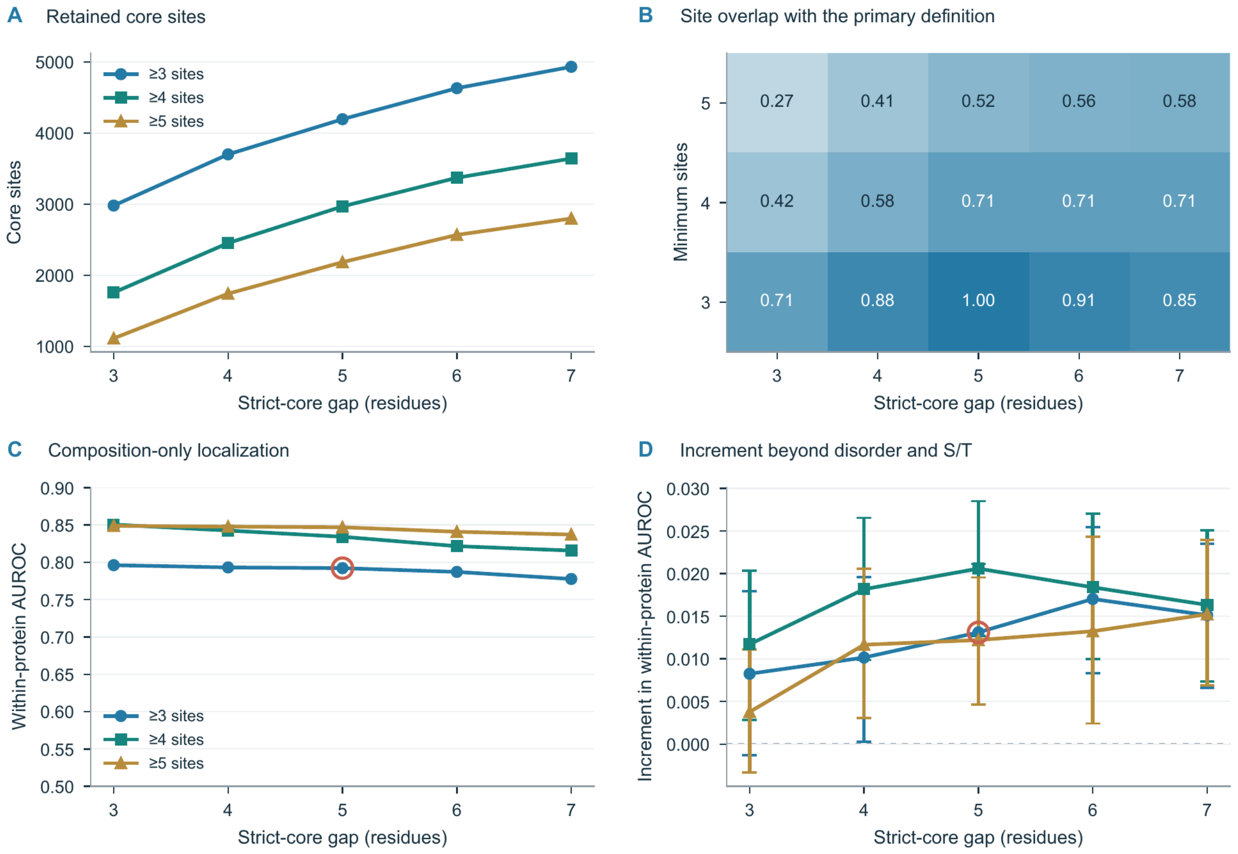


**Figure S2. Sensitivity to the region definition, related to Figures 2 and 3.** (A) Number of retained strict core sites across core gaps of 3–7 residues and minimum component sizes of 3–5 sites, with the final grouping gap fixed at 10. (B) Jaccard similarity of each core-site set to the primary 5-residue, 3-site definition. (C) Macro-averaged composition-only within-protein area under the receiver operating characteristic curve after refitting the protein-grouped model for each of the 15 strict-core definitions. The red ring marks the primary definition. (D) Paired within-protein area-under-the-curve increment from adding composition to disorder and serine/threonine density. Whiskers show 95% protein-bootstrap intervals; the red ring marks the primary definition. The full catalog grid also varies the final grouping gap across 8, 10 and 12 residues. The complete grid is reported in Table S3.

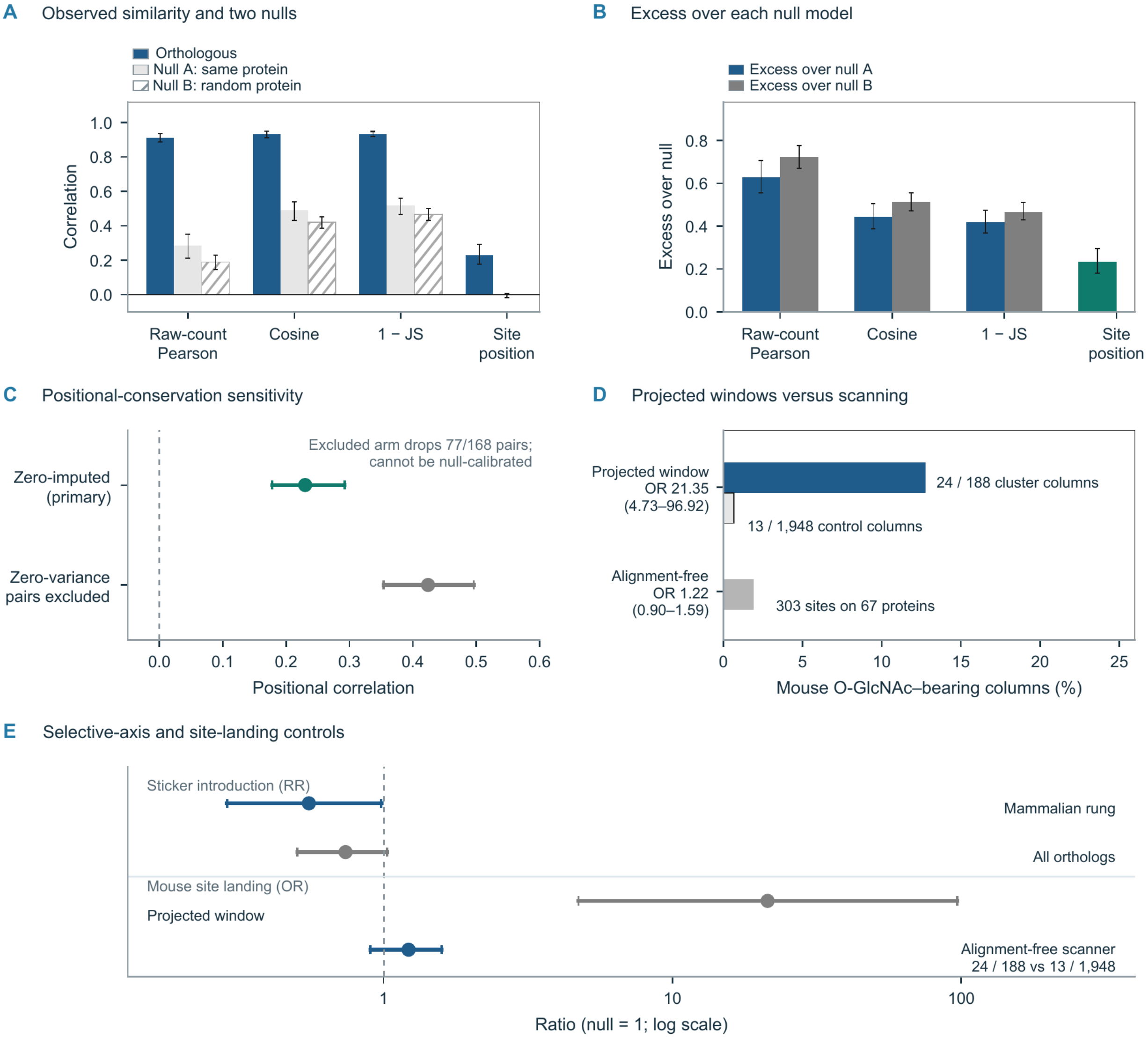



**Figure S3. Null calibration of conservation and site landing, related to Figure 4.** (A) Orthologous-pair composition and position correlations alongside two nulls: equal-length windows from the same ortholog protein and equal-length windows from a different ortholog protein. (B) Excess over each null for the same metrics. Composition is scored by raw-count Pearson correlation, cosine similarity of normalized frequencies, and one minus Jensen–Shannon divergence. Modified-position similarity uses binary site vectors with zero imputation. (C) Modified-position correlation with zero imputation, the primary analysis, and after excluding zero-variance pairs. The excluded arm loses 77 of 168 pairs and cannot be calibrated against null windows that almost never carry annotated ortholog sites. (D) Mouse-site landing under the projected-window and alignment-free-scanner estimands. Event counts are displayed; these analyses answer different questions and are not treated as replications of one another. (E) Acidic/aromatic-residue introduction rate ratios at the mammalian and all-ortholog rungs, and mouse-site landing under projected-window and alignment-free scanner analyses.

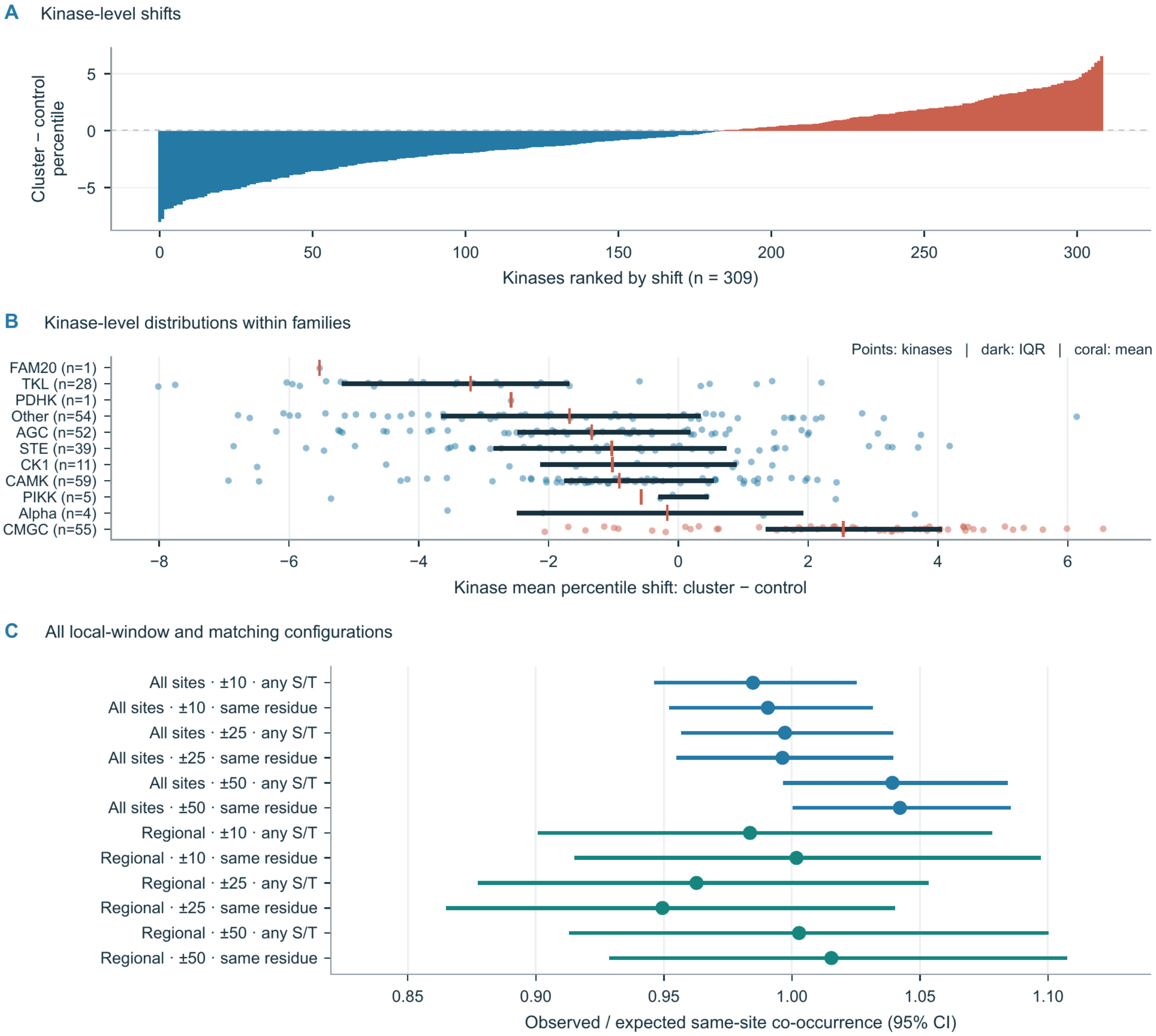



**Figure S4. Kinase preferences and co-occurrence sensitivity, related to Figure 5.** (A) Ranked cluster-minus-control mean kinase-score percentile shifts for all 309 serine/threonine kinase matrices. Color denotes shift sign. (B) Individual kinase shifts grouped by eleven families, with family counts, mean ticks and interquartile spans. Vertical jitter separates points only; single-kinase families have no distribution interval. Kinases share site pairs and are not independent biological replicates. (C) Observed-to-expected same-site co-occurrence for all twelve combinations of site universe, local-window width and residue matching. Points show ratios and whiskers show 95% whole-protein bootstrap intervals. Eleven of twelve intervals contain 1; the primary analysis is the all-site, ±25-residue, residue-matched configuration.
