## Supplementary material for "Sweet spots, not hotspots: how regional amino-acid composition predicts clustered sugar modification across the soluble proteome": Code and Data Access

Sweet spots: code and data access

Authors
Filip Rumenovski and Charlie Fehl
Department of Chemistry, Wayne State University

Analysis repository
https://github.com/filiprumenovski/sweet-spots

Exact submitted version
Tag: v1.1.2
Commit: cf9eb75eabb184df15b4e94afd8e682f1c4967f4
https://github.com/filiprumenovski/sweet-spots/tree/v1.1.2

Archived version
Version DOI: https://doi.org/10.5281/zenodo.24383601
Concept DOI: https://doi.org/10.5281/zenodo.21922595

One-command reproduction
Run ./reproduce in a fresh clone; it installs the pinned environment, downloads and verifies the inputs,
reruns the workflow and audits the results. Verified 19 November 2026: all 1,873 checks passed (73 min, Apple M4).

Redistributable input data
https://github.com/filiprumenovski/sweet-spots/releases/tag/inputs-v1

Supplemental input data (CC BY-NC-SA 4.0)
https://doi.org/10.5281/zenodo.23330269
Three inputs derived from third-party resources (O-GlcNAcAtlas, MSU/RGAP rice sequences, and a unified PTM
table that includes the PhosphoSitePlus release of 16 February 2024, PSP_v6-7-4). ./reproduce downloads them
automatically. The code is MIT-licensed.
